# *PANCprofiler*: a transcriptional framework for resolving tumour-cell heterogeneity and therapeutic vulnerabilities in pancreatic cancer

**DOI:** 10.64898/2026.12.03.770744

**Authors:** Nicolas Fraunhoffer, Vladimir Chocoloff, Brice Chanez, Jeremy Ariey-Bonnet, Julie Roques, Nina Radosevic-Robin, Stéphane Audebert, Luc Camoin, Chloe Freyermuth, Daniel J. Renouf, Vinciane Rebour, Laure Monard, Thierry Conroy, Alice Boileve, Anirban Maitra, Remy Nicolle, Jerome Cros, Pascal Hammel, Juan L. Iovanna, Nelson Dusetti

## Abstract

Pancreatic ductal adenocarcinoma (PDAC) exhibits extensive tumour-cell heterogeneity, yet its patient-specific configuration and therapeutic implications remain unclear. Using single-cell RNA sequencing of 41 patient-derived PDAC cultures, we developed *PANCprofiler*, a transcriptional framework identifying 28 recurrent tumour-cell programs and four tumour-cell macrostates: Classical, Squamoid, Squamous and EMT-like. These macrostates coexisted within individual tumours, varied between patients and were recovered across independent cohorts. They were associated with clinical outcomes, with Classical and Squamous defining a prognostic axis with the most favourable and adverse outcomes, respectively. Treatment was associated with reduced Squamoid and increased EMT-like tumour-cell proportions. Within individual macrostates, distinct transcriptional programs showed different drug responses. Analysis of treatment-induced pathways identified ATF3 as a candidate modulator of drug response. Pharmacological induction of ATF3 reduced cytotoxic responses to standard-of-care chemotherapies while enhancing cytotoxic responses to daraxonrasib.

## Introduction

Pancreatic ductal adenocarcinoma (PDAC) remains highly lethal, with approximately 13% five-year survival and limited responses to systemic therapy^1,2^ . Chemotherapy remains central to treatment, while selected patients benefit from biomarker-guided approaches, including platinum agents and PARP inhibition for homologous-recombination deficiency or therapies targeting rare alterations such as NRG1 fusions^3–5^. The RAS(ON) multi-selective inhibitor daraxonrasib has recently shown a survival benefit over chemotherapy in previously treated metastatic PDAC, yet objective responses were limited to 31.6% of patients^6^. Understanding the tumour-cell configurations underlying variable therapeutic susceptibility is therefore critical.

Resistance may arise from pre-existing phenotypic diversity, treatment-induced adaptation and reversible drug-tolerant states^7–12^. PDAC heterogeneity is commonly described along a classical-to-basal-like subtype continuum^13–16^, but single-cell and spatial studies have identified intermediate and hybrid states that coexist across subtype identities^17–20^. Furthermore, microenvironmental signals influence the occurrence of these states and their responses to therapy^21,22^.

How transcriptional programs distinguish tumour cells within established PDAC subtypes, and how these differences relate to treatment exposure and drug response, remain incompletely understood. Here, we developed *PANCprofiler*, a multilevel framework that characterises the PDAC phenotypic landscape across three organisational levels, from recurrent transcriptional programs to intermediate cell states and broad tumour-cell macrostates. We derived this framework from single-cell transcriptomes of patient-derived PDAC cultures and evaluated it in independent patient cohorts and spatial datasets. Drug response profiling examined whether differences in program composition within the same macrostates were associated with responses to chemotherapy and RAS inhibition.

## Results

### Identification of recurrent transcriptional programs in patient-derived PDAC cultures

We compared patient-derived preclinical models to select a setting for transcriptional program discovery, according to the higher tumour cell heterogeneity. These preclinical systems reduce the influence of patient-specific microenvironmental pressures that may favour transient phenotypes and mask more stable tumour-cell features. We applied unsupervised clustering to bulk transcriptomic data from 44 patient-derived cell cultures (PDCs), 38 patient-derived organoids (PDOs) and 90 patient-derived xenografts (PDXs) generated within PaCaOmics (Fig. 1a). We identified six phenotypic clusters among PDCs and three each among PDOs and PDXs (Fig. 1b; Extended Data Fig. 1a,b). Using gene set enrichment analysis, we compared the differentially expressed genes of each PDC cluster with signatures derived from PDO and PDX clusters and from established PDAC classifiers (Fig. 1c,d). PDC clusters recapitulated phenotypes identified in PDOs and PDXs as well as those captured by the classifiers. PDCs also revealed additional phenotypes, such as C3, which was not identified in PDOs, PDXs or any of the classifiers examined. Drug sensitivity also differed between PDC bulk-expression clusters (χ^2^=30.13, *P*=0.01; Extended Data Fig. 1c), with greater resistance in the mesenchymal, C4, and intermediate groups, C5 and C6. The transcriptional diversity and differential drug responses observed across PDCs supported their use for program discovery.

**Figure 1.**
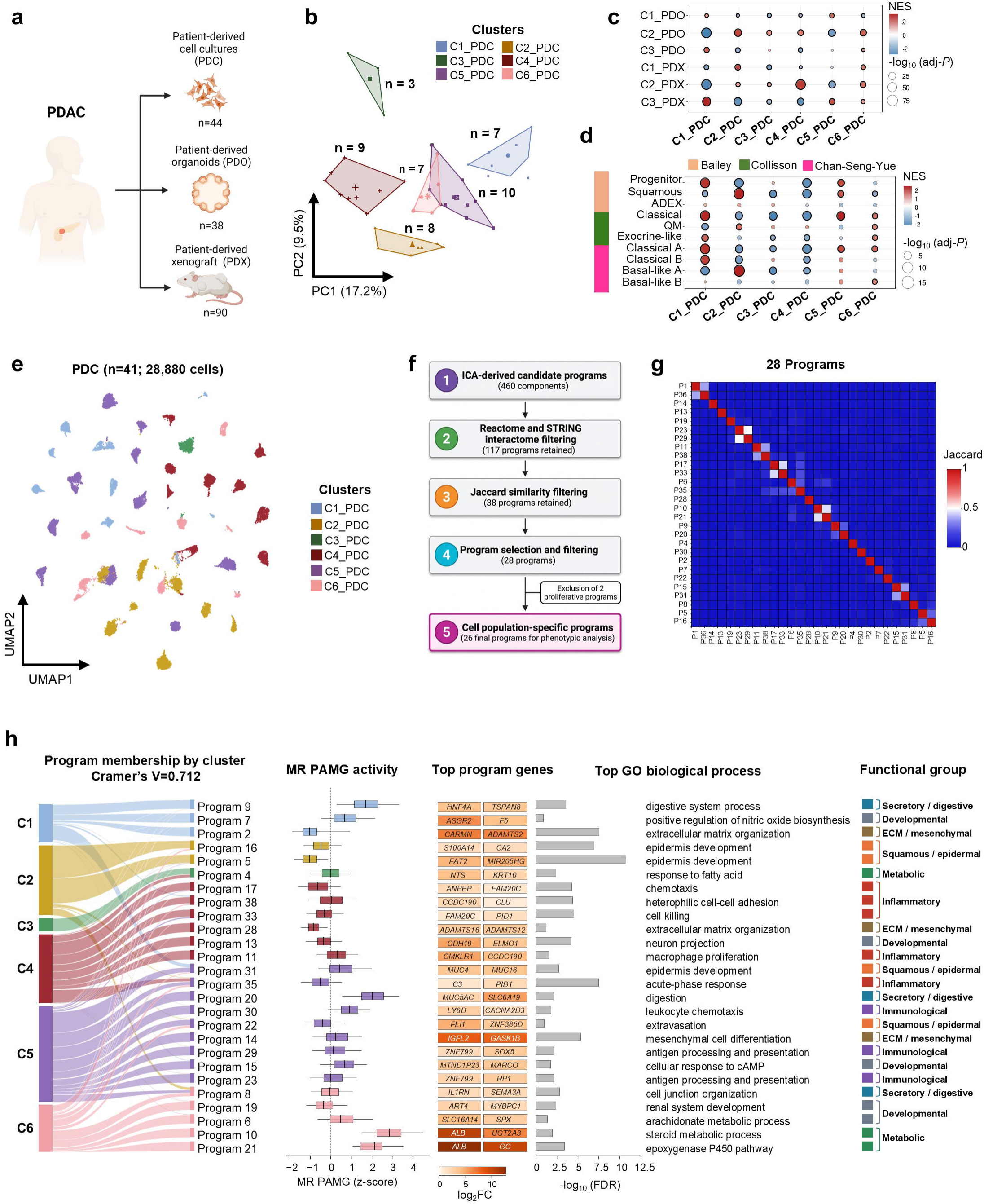
Patient-derived PDAC models reveal six bulk transcriptional clusters and 28 recurrent tumour-cell programs. **a**, Overview of the patient-derived PDAC collections analysed by bulk transcriptomics: 44 patient-derived cell cultures (PDCs), 38 patient-derived organoids (PDOs) and 90 patient-derived xenografts (PDXs). **b**, Principal-component analysis (PCA) of bulk PDC transcriptomes (PC1, 17.2% of variance; PC2, 9.5%), coloured by six transcriptional clusters identified by unsupervised clustering (C1_PDC, n = 7; C2_PDC, n = 8; C3_PDC, n = 3; C4_PDC, n = 9; C5_PDC, n = 10; C6_PDC, n = 7). Polygons indicate cluster convex hulls and symbols indicate centroids. **c**, Gene set enrichment analysis (GSEA) of independently derived PDO (C1_PDO, n = 19; C2_PDO, n = 5; C3_PDO, n = 14) and PDX (C1_PDX, n = 21; C2_PDX, n = 4; C3_PDX, n = 65) cluster signatures across the six PDC clusters. Dot colour indicates normalised enrichment score (NES), and size indicates −log₁₀ Benjamini–Hochberg-adjusted *P* value. Cluster labels are specific to each model collection and do not denote equivalent groups across collections. **d**, Enrichment of published PDAC subtype signatures from Bailey (progenitor, squamous and ADEX), Collisson (classical, quasi-mesenchymal and exocrine-like) and Chan-Seng-Yue (classical A/B and basal-like A/B) across the six PDC clusters. Display conventions are as in **c**. **e**, Uniform manifold approximation and projection (UMAP) of 28,880 quality-controlled tumour cells from 41 PDCs profiled by Evercode Whole Transcriptome v2 single-cell RNA sequencing, coloured by the bulk transcriptional cluster of the culture of origin. Harmony-adjusted coordinates were used for visualisation; transcriptional-program discovery used unintegrated expression profiles. **f**, Workflow for identifying recurrent tumour-cell transcriptional programs. Independent component analysis across ten balanced subsamples generated 460 candidate components, of which 117 were retained following assessment of recurrence, gene overlap, STRING network coherence and Reactome enrichment. Consolidation at Jaccard similarity ≥0.5, together with retention of restricted but coherent signatures, yielded 38 candidate programs. Filtering by AUCell activity-distribution skewness identified 28 recurrent programs. **g**, Pairwise Jaccard similarity between gene sets of the 28 retained programs, ordered by hierarchical clustering. All off-diagonal similarities were below the consolidation threshold of 0.5. **h**, Relationships between bulk transcriptional clusters and recurrent programs. Left, alluvial diagram showing program membership across the six PDC clusters (Cramér’s V = 0.712); ribbon width represents the number of cells assigned to each program within each cluster. Centre left, molecular gradient of pancreatic adenocarcinoma (MR PAMG) activity among cells assigned to each program, expressed as z-scores. Boxes indicate medians and interquartile ranges; whiskers extend to 1.5 times the interquartile range. Centre, top-ranked program genes identified by pseudobulk differential expression, coloured by log₂ fold change relative to other programs. Centre right, most significantly enriched Gene Ontology biological process for each program (−log₁₀ false discovery rate). Right, functional annotation into secretory/digestive, developmental, extracellular matrix (ECM)/mesenchymal, squamous/epidermal, metabolic, inflammatory and immunological categories. Proliferation-associated Programs 1 and 36 were excluded from subsequent phenotypic analyses.

Bulk profiles can cover up transcriptional differences between cells within the same culture. We therefore performed single-cell RNA sequencing of 41 PDCs, retaining 28,880 tumour cells after quality filtering (Fig. 1e). We used independent component analysis (ICA) to identify transcriptional programs, defined as gene sets capturing coordinated expression across cells, and assessed their recurrence and biological coherence (Fig. 1f; Supplementary Fig. 1a,b). From 460 candidate ICA components, we identified 28 non-redundant transcriptional programs, each defined by 80 genes (Fig. 1g). Excluding the proliferation-associated Programs 1 (mitosis) and 36 (replication stress), the remaining 26 tumour cell-specific programs were used for phenotypic analyses.

The 26 non-proliferative programs broadly recapitulated the bulk transcriptional groups while resolving heterogeneity within them (Cramér’s V = 0.712; Fig. 1h). The programs varied along the regulon-based PDAC molecular gradient (PAMG) and in their epithelial-mesenchymal transition (EMT) and squamous signature scores (Fig. 1h and Supplementary Fig. 1c). Gene Ontology (GO) over-representation analysis was used to functionally annotate the transcriptional programs (Fig. 1h). Secretory/digestive and metabolic programs showed the highest PAMG scores, whereas the remaining programs extended towards the basal-like end of the gradient and differed in their EMT and squamous scores. In 68.3% of PDCs, at least 60% of cells were assigned to a single transcriptional program, while the remaining cells were assigned to other programs within the same functional group (Supplementary Fig. 1d). Thus, distinct transcriptional programs within these cultures converged on a shared functional phenotype.

Next, we contrasted the 26 non-proliferative programs with published single-cell classifications and histological morphotypes. In Raghavan et al.^21^ classification, Programs 9 and 20 mapped to the classical state, whereas most other programs mapped to the basal-like state (Extended Data Fig. 1d). These basal-like programs showed distinct enrichment patterns for the subtypes described by Hwang et al.^17^ (Extended Data Fig. 1e). Finally, we examined how the programs related to glandular (GL), transitional (TR) and undifferentiated (UN) histological morphotypes (Extended Data Fig. 1f,g), defined by Di Chiaro et al.^23^ Program-inferred morphotypes were positively associated with the histology observed in the corresponding PDXs, and most programs mapped to the TR morphotype. Together, these analyses showed that the identified programs resolved greater phenotypic diversity within the basal-like landscape than previous classifiers, while preserving associations with histological architecture across model systems.

### PDAC tumour-cell phenotypic landscape is defined by four macrostates

To unravel the regulatory framework underlying PDAC phenotypic heterogeneity, we adopted a bottom-up approach integrating the 26 tumour-cell transcriptional programs applying single-cell trajectories analysis to identify intermediate cell states and organize them into higher-order macrostates (Fig. 2a). This integrated landscape was called *PANCprofiler*. Trajectory analysis identified three major transcriptional paths encompassing nine cell states (CS1-CS9; Fig. 2b). Their transcriptional profiles and CytoTRACE 2 differentiation estimates are shown in Extended Data Fig. 2a. Consensus clustering grouped the nine intermediate cell states into four tumour-cell macrostates: Squamous, Squamoid, Classical and EMT-like (Extended Data Fig. 2b). These macrostates captured distinct dimensions of tumour-cell phenotype and showed preferential expression of KRT17, FUT2, HNF4A and ZEB2, respectively (Extended Data Fig. 2c,d). Each occupied a preferential region of the transcriptional space (Fig. 2c). Transcription-factor activity inferred using CollecTRI^24^ differed between macrostates, with GRHL2, SNAI2, and ZEB1 in EMT-like cells, AP-1 and TP63-associated activity in Squamous cells, and reduced EMT- and SMAD-associated activity in Squamoid cells (Extended Data Fig. 2e). No significant transcription-factor activity signature was detected for the Classical macrostate.

**Figure 2.**
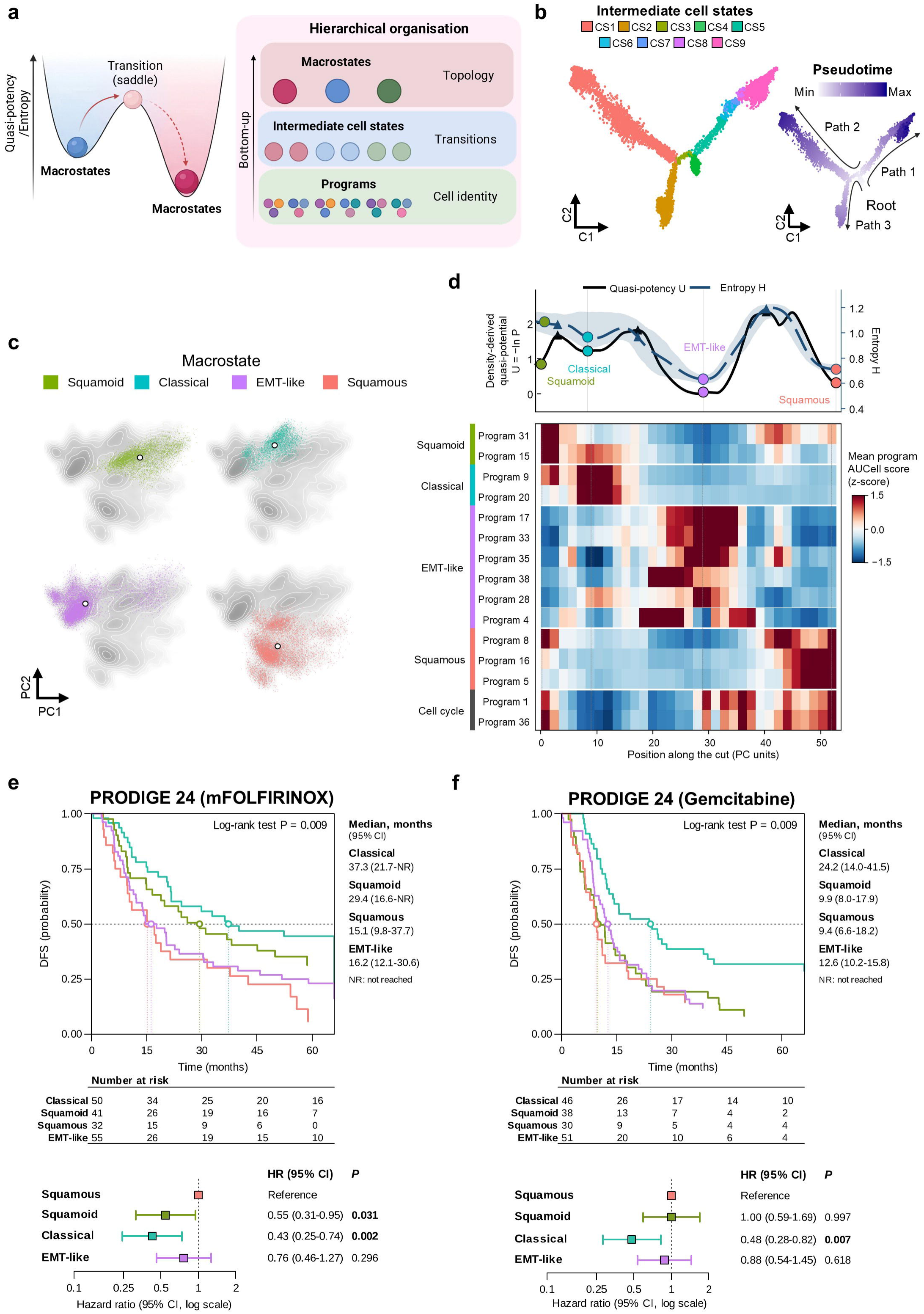
Hierarchical organisation of PDAC tumour-cell identity within a phenotypic landscape and its association with clinical outcome. **a**, Conceptual framework of PDAC phenotypic organisation. Left, schematic representation of states as distinct basins within a hypothetical phenotypic landscape, separated by saddle regions through which cellular transitions may occur. Right, hierarchical organisation linking recurrent transcriptional programs, intermediate cell states and four tumour-cell states. Program combinations contribute to cell-state identity, whereas state organisation is represented by the topology of a density-derived landscape. **b**, Monocle 2 trajectory embedding of PDC tumour cells coloured by nine intermediate cell states (CS1-CS9; left) or pseudotime (right). **c**, Distribution of PDC tumour cells in the PC1-PC2 plane, stratified by state. Grey contours represent the global cell-density estimate, shared across panels; coloured points indicate state-assigned cells, and white circles identify the modes of the corresponding state-specific density estimates. **d**, Transcriptional landscape along a path connecting the four state density modes. Top, density-derived quasi-potential, U = −ln(P/Pmax), evaluated along the minimum accumulated-cost path (black, left axis), and state-assignment entropy, calculated as the Shannon entropy of normalised AUCell activities of the four tumour-cell state signatures (blue, right axis). Entropy ranges from 0, indicating dominance of one state signature, to ln 4, indicating equal relative activity of all four signatures. The blue band represents a 95% confidence interval obtained by culture-level bootstrap resampling. Coloured circles mark state density modes and triangles the maxima of quasi-potential along the connecting path segments. Entropy and quasi-potential were correlated (Spearman ρ ≈ 0.6) and were not interpreted as independent measures of landscape organisation. Bottom, mean AUCell activities of transcriptional programs along the same path, aggregated into bins and z-scored across bins. Non-proliferative programs are grouped by associated state; Programs 1 and 36 are shown separately as cell-cycle references. **e**, Disease-free survival (DFS) in the mFOLFIRINOX arm of PRODIGE-24/CCTG PA6, stratified by predominant state inferred from bulk transcriptomes (log-rank *P*=0.009). Kaplan–Meier curves are accompanied by median DFS with 95% confidence intervals, numbers at risk and Cox proportional-hazards estimates using Squamous as the reference state. **f**, As in **e**, for the gemcitabine arm (log-rank *P*=0.009). NR, not reached.

To determine how the landscape architecture might constrain phenotypic plasticity, we reconstructed a cross-sectional profile connecting the four macrostates, integrating cell-density distributions with Shannon entropy of macrostate assignments (Fig. 2d). Entropy was lower within state-associated regions and higher at their boundaries. EMT-like and Squamous regions showed lower entropy and higher density-derived barriers than Classical and Squamoid regions (Extended Data Fig. 2f). We then examined the representation of these macrostates in patient tumours. Across tumour-cell-enriched samples from 46 patients, the predominant state inferred from aggregated pseudobulk transcriptomes showed 80% concordance with the most frequent state across spatially separated tumour subsamples (κ = 0.53, 95% CI 0.34–0.70; Extended Data Fig. 2g). Most tumours contained multiple macrostates, indicating an intrinsic high heterogeneity in PDAC tumours, despite the presence of a predominant phenotypic state.

Macrostate composition also varied across clinical contexts. In an independent cohort of 443 patients, advanced-stage disease was associated with reduced Classical representation and increased Squamous and EMT-like phenotypes (χ^2^=106.31, *P*<0.001; Extended Data Fig. 3a). Similarly, macrostate distributions differed according to the anatomical site of recurrence in 84 tumours (χ^2^=32.18, *P*=0.001; Extended Data Fig. 3b).

To determine the clinical relevance of this phenotypic organisation, we evaluated the association between predominant state and patient outcome in the PRODIGE 24^25,26^ cohort. Macrostate assignment was significantly associated with disease-free survival in both the mFOLFIRINOX and gemcitabine arms (log-rank *P*=0.009 for both; Fig. 2e,f), with Classical tumours consistently exhibiting the most favourable outcomes. The association between state assignment and cancer-specific survival did not reach statistical significance in the mFOLFIRINOX arm (*P*=0.052; Extended Data Fig. 3c) but was significant in the gemcitabine arm (*P*=0.008; Extended Data Fig. 3d). Furthermore, macrostate identity was associated with relapse risk across treatment groups, with Classical and Squamous phenotypes displaying the lowest and highest risks, respectively (Extended Data Fig. 4a,b). The clinical relevance of this phenotypic classification extended to an independent metastatic cohort^27^, where macrostate assignment was associated with progression-free survival (*P*=0.012; Extended Data Fig. 4c), although no significant association with overall survival was observed (*P*=0.161; Extended Data Fig. 4d). These findings highlight the clinical relevance of *PANCprofiler* in distinguishing macrostates with consistent prognostic patterns across treatments, such as Classical and Squamous, from those with treatment-dependent outcomes, such as Squamoid.

### Treatment-associated changes in tumour-cell phenotypic landscape

Based on the tumour-cell landscape characterised in PDCs, we hypothesised that the higher-entropy Classical and Squamoid macrostates may exhibit greater phenotypic plasticity, potentially favouring transitions towards the more constrained EMT-like macrostate. To investigate treatment-associated changes in landscape composition, we analysed the Hwang et al. single-nucleus RNA-sequencing cohort, comprising 18 treatment-naïve and 25 neoadjuvant-treated tumours. Treated tumours exhibited increased phenotypic diversity, measured by Shannon and Pielou indices (*P*=0.029 and *P*<0.001, respectively; Fig. 3a), accompanied by significant Squamoid depletion (*P*=0.010) and EMT-like enrichment (*P*=0.003), without significant changes in Classical or Squamous representation. A concordant pattern emerged in the independent Werba et al.^18^ cohort (Extended Data Fig. 5a). We then analysed 108 pre- and post-treatment profiles from 41 patients. Among the 32 patients with unambiguous predominant-macrostate assignments at both time points, Squamoid and Classical assignments decreased from 34.4% to 12.5% and from 31.2% to 12.5%, respectively, whereas EMT-like assignments increased from 6.2% to 59.4% (Fig. 3b). Bayesian mixed-effects modelling supported these changes. Pretreatment and post-treatment assignments showed limited association (Cramér’s V = 0.252). Exploratory GeoMx profiling of two additional paired cases showed a numerical decrease in Squamoid and increase in EMT-like representation (Extended Data Fig. 5b). Together, these findings suggest that therapeutic exposure reshapes the PDAC phenotypic landscape towards EMT-like configurations.

**Figure 3.**
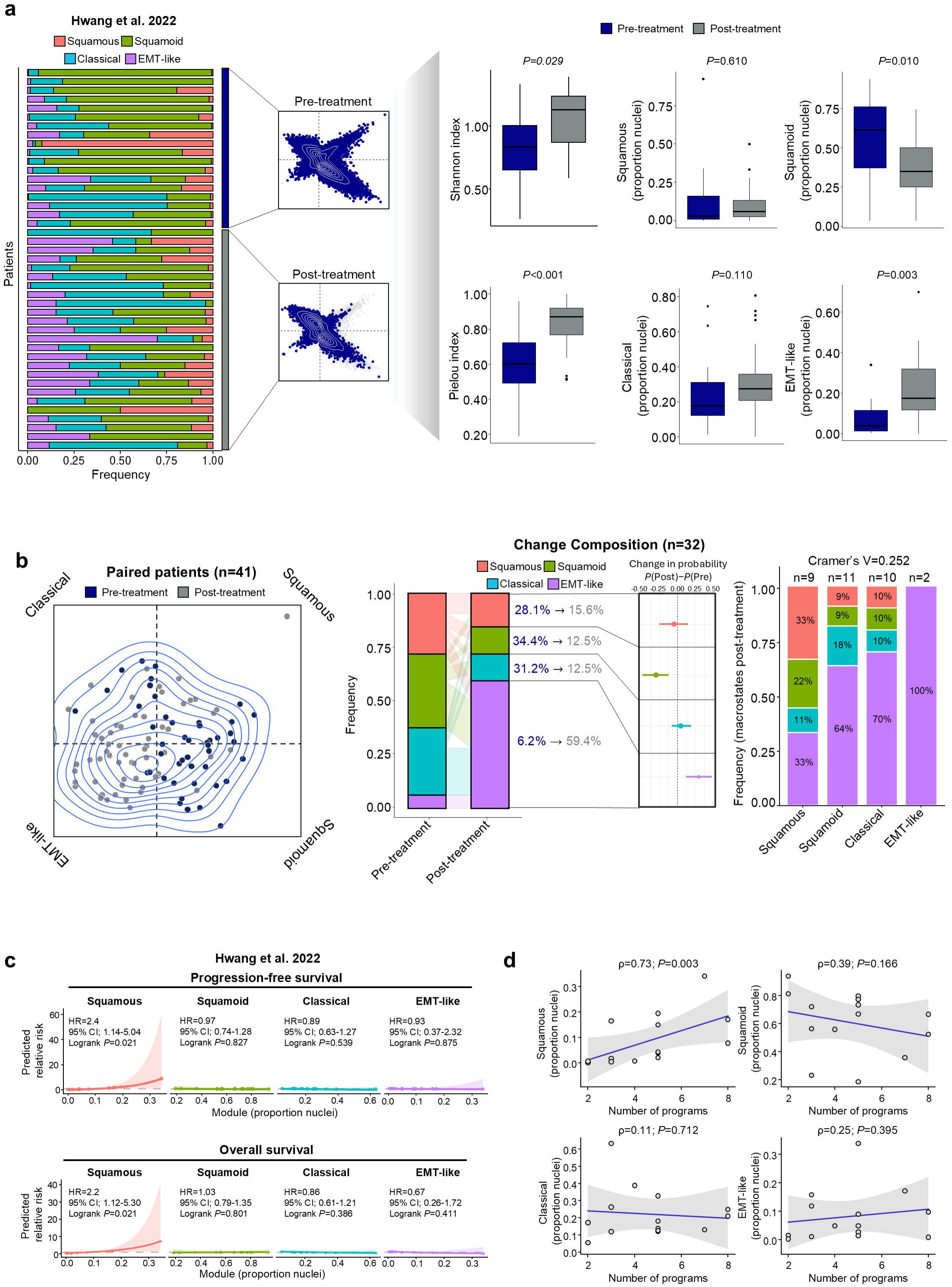
Treatment-associated redistribution of PDAC states towards EMT-like phenotypes and their clinical associations. **a**, state composition and diversity in the Hwang *et al.* (2022) single-nucleus cohort. Left, proportions of malignant nuclei assigned to each state within individual tumours, grouped by treatment status (dark blue, pretreatment; grey, post-treatment). Insets show the distribution of nuclei in state space, with contours indicating density. Right, patient-level Shannon diversity (*P*=0.029), Pielou evenness (*P*<0.001) and state proportions: Squamous (*P*=0.610), Squamoid (*P*=0.010), Classical (*P*=0.110) and EMT-like (*P*=0.003). Boxes indicate medians and interquartile ranges, whiskers extend to 1.5 times the interquartile range, and points represent outliers. P values were calculated using two-sided Wilcoxon rank-sum tests. **b**, Longitudinal analysis of paired pre- and post-treatment samples. Left, distribution of 108 bulk transcriptomic profiles from 41 patients (46 pretreatment and 62 post-treatment) in state space, with contours indicating overall density. Centre left, changes in predominant state composition among 32 patients with unambiguous assignments at both time points. Ribbons connect paired patient assignments, and percentages indicate the proportion of patients assigned to each state before and after treatment. Centre right, posterior changes in state probabilities estimated using Bayesian categorical mixed-effects regression with treatment as a fixed effect and patient as a random intercept. Points indicate posterior medians and horizontal lines 95% credible intervals. Right, distribution of post-treatment predominant states stratified by pretreatment assignment (Cramér’s V = 0.252; n = 32). Numbers above bars indicate patients in each pretreatment category. **c**, Associations between pretreatment state proportions and progression-free survival (top) or overall survival (bottom) in the Hwang cohort. Curves show model-predicted relative risk across the observed range of each state proportion, with shaded 95% confidence intervals. Hazard ratios, 95% confidence intervals and reported P values are indicated for separate univariable Cox proportional-hazards analyses. **d**, Association between the number of detected transcriptional programs and the proportion of malignant nuclei assigned to each state. Each point represents a patient; lines show linear fits with 95% confidence intervals. Spearman correlation coefficients (ρ) and P values are indicated.

Transcriptional program proportions also differed between treatment groups (Extended Data Fig. 6a,b). Classical-associated Program 9 showed a reduction of 15.9% and 13.8% in the Hwang and Werba cohorts, respectively (Extended Data Fig. 6a,b), despite the absence of significant changes in overall Classical representation (Fig. 3a and Extended Data Fig. 5a). Squamoid-associated epidermal programs also tended to decline, whereas EMT-like enrichment was accompanied by increased representation of inflammatory, acute-phase and immune-associated programs, alongside mesenchymal features. In contrast, metabolic and developmental programs exhibited more heterogeneous responses. Together, these findings suggest that treatment reshapes program composition and macrostate representation while preserving the predominant macrostate identities of individual programs.

We examined associations between pretreatment tumour-cell macrostate composition, the number of detected programs and clinical outcomes. In the Hwang cohort, greater Squamous representation was associated with poorer progression-free survival (HR=2.40, 95% CI 1.14–5.04; *P*=0.021) and overall survival (HR=2.20, 95% CI 1.12–5.30; *P*=0.021; Fig. 3c). Squamous abundance correlated positively with the number of detected transcriptional programs (ρ = 0.73, *P*=0.003; Fig. 3d); this association was not observed for the other macrostates. At the program level, Classical-associated Program 9 was enriched in patients with favourable outcomes (*P*=0.009; Extended Data Fig. 6c), whereas Squamous-associated Program 16 was associated with adverse outcomes (*P*=0.026; Extended Data Fig. 6c). Tumours from patients who died with disease exhibited a greater number of programs than those from patients with no evidence of disease (*P*=0.035; Extended Data Fig. 6d).

We examined anatomical variation in tumour-cell states and programs using the Visium cohort reported by Pei et al.²⁷, comprising five treatment-naïve and eight treated patients. Spatial profiling confirmed a pronounced representation of Squamous and EMT-like states, alongside substantial patient- and organ-specific heterogeneity across primary tumours and liver, lung and peritoneal metastases (Fig. 4a). Compared with treatment-naïve patients, treated patients showed numerically higher Classical representation in lung metastases and lower Classical representation in primary tumours (Fig. 4b). Concomitantly, patients with higher overall survival displayed the presence of Program 9, aligned with our observations in the non-metastatic cohorts (Fig. 4a). Program composition also varied across anatomical sites. In lung metastases, treated specimens showed a reduction in Program 9 and increase in Program 2 (Extended Data Fig. 7), despite higher overall Classical representation. In contrast, liver metastases were enriched in the Squamous macrostate (Fig. 4b) and showed increased representation of Program 9 assigned to the Squamoid macrostate (Extended Data Fig. 7). These findings suggest that treatment has a more limited impact on a metastatic landscape already dominated by Squamous and EMT-like macrostates, while anatomical context shapes the programs expressed within them.

**Figure 4.**
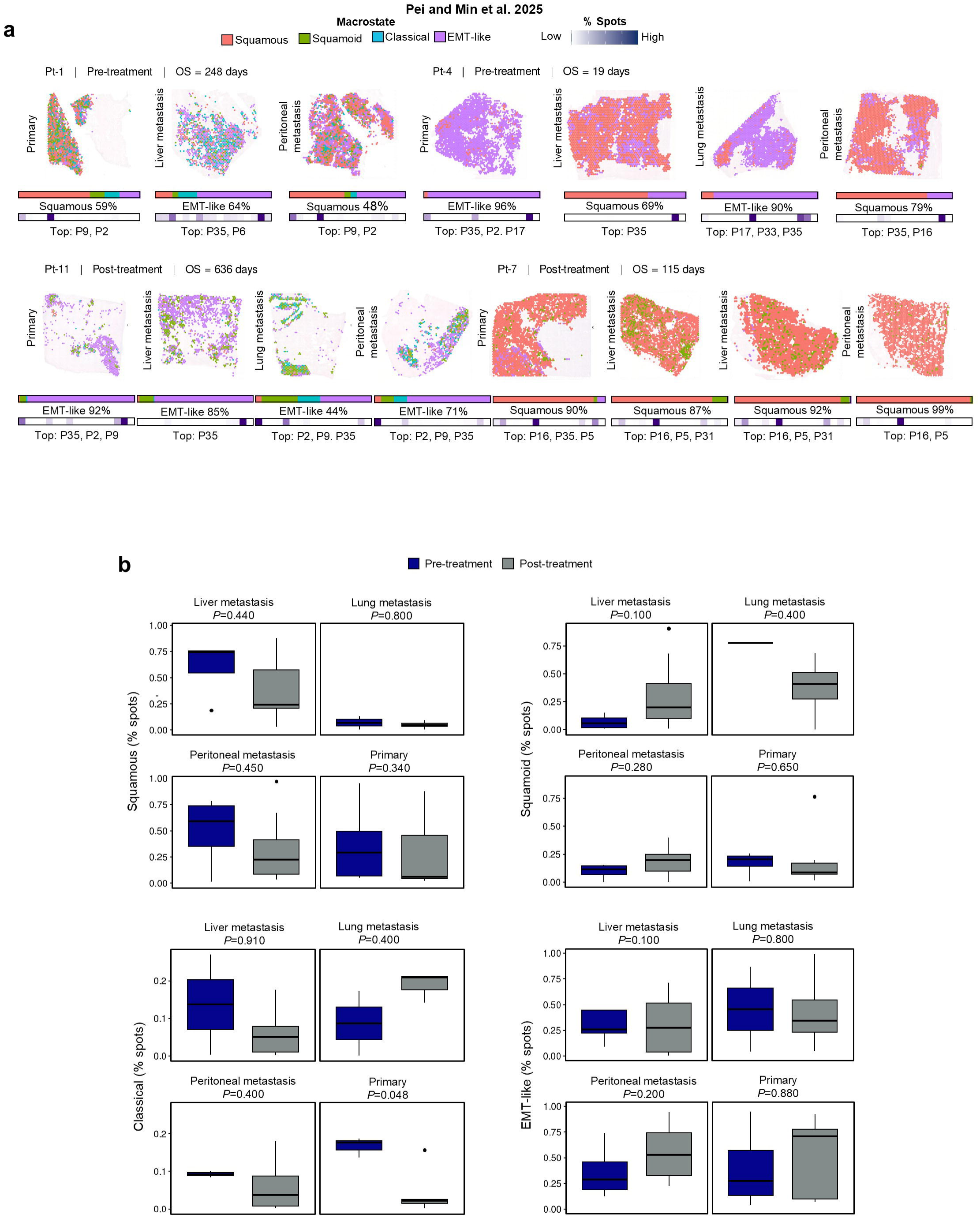
Anatomical heterogeneity of PDAC states across primary and metastatic sites. **a**, Spatial distribution of tumour-cell states across 48 Visium samples from 13 patients with advanced PDAC (Pei et al., 2025), including five treatment-naïve and eight previously treated patients. Representative primary tumours and liver, lung and peritoneal metastases are shown for two treatment-naïve patients (Pt-1, overall survival (OS) = 248 days; Pt-4, OS = 19 days) and two treated patients (Pt-11, OS = 636 days; Pt-7, OS = 115 days). Tumour-associated spots are coloured by predominant state assignment. Beneath each section, stacked bars indicate state composition, with the dominant state and its percentage of spots indicated. Greyscale tracks summarise relative state representation, and the most abundant transcriptional programs are listed. **b**, State composition across anatomical sites in treatment-naïve (dark blue) and treated (grey) patients. Boxplots show the proportions of tumour-associated spots assigned to Squamous, Squamoid, Classical and EMT-like states in primary tumours and liver, lung and peritoneal metastases. Boxes indicate medians and interquartile ranges, whiskers extend to 1.5 times the interquartile range, and points represent outliers. *P* values were obtained using two-sided Wilcoxon rank-sum tests. A nominal difference was observed for Classical representation in primary tumours (*P*= 0.048), but none of the 16 comparisons remained significant after multiple-testing correction. Analyses were exploratory given the limited number of independent patients.

### Transcriptional programs distinguish drug responses within tumour-cell states

We tested whether drug responses differed between PDCs enriched for distinct transcriptional programs, including programs associated with the same tumour-cell macrostate. We profiled 11 PDCs, each enriched for a recurrent transcriptional program and supported by proteomic characterisation (Supplementary Fig. 1d and 2A), against gemcitabine, paclitaxel, 5-fluorouracil, oxaliplatin, SN38, and the RAS(ON) multi-selective inhibitor daraxonrasib. Time-resolved, growth-rate-corrected measurements revealed heterogeneous cytotoxic, cytostatic and non-responsive profiles across transcriptional configurations (Fig. 5a; Supplementary Fig. 3). PDCs enriched for Classical-associated Program 9 showed sensitivity to several chemotherapies. Those enriched for Squamous-associated Programs 5 and 16 showed pronounced cytotoxic GR responses to paclitaxel but more limited effects with 5-fluorouracil and oxaliplatin. PDCs enriched for Squamoid-associated Program 31 generally showed limited chemotherapy sensitivity. Among EMT-like-associated cultures, Program 4-enriched PDCs retained sensitivity to gemcitabine and SN38, whereas Program 35-enriched PDCs showed broader relative resistance. Program 35 was enriched near the low-entropy core of the EMT-like region, whereas Program 4 was enriched towards its boundaries (Fig. 2d). Their contrasting drug responses raise the possibility that position within a state-associated region is related to therapeutic sensitivity.

**Figure 5.**
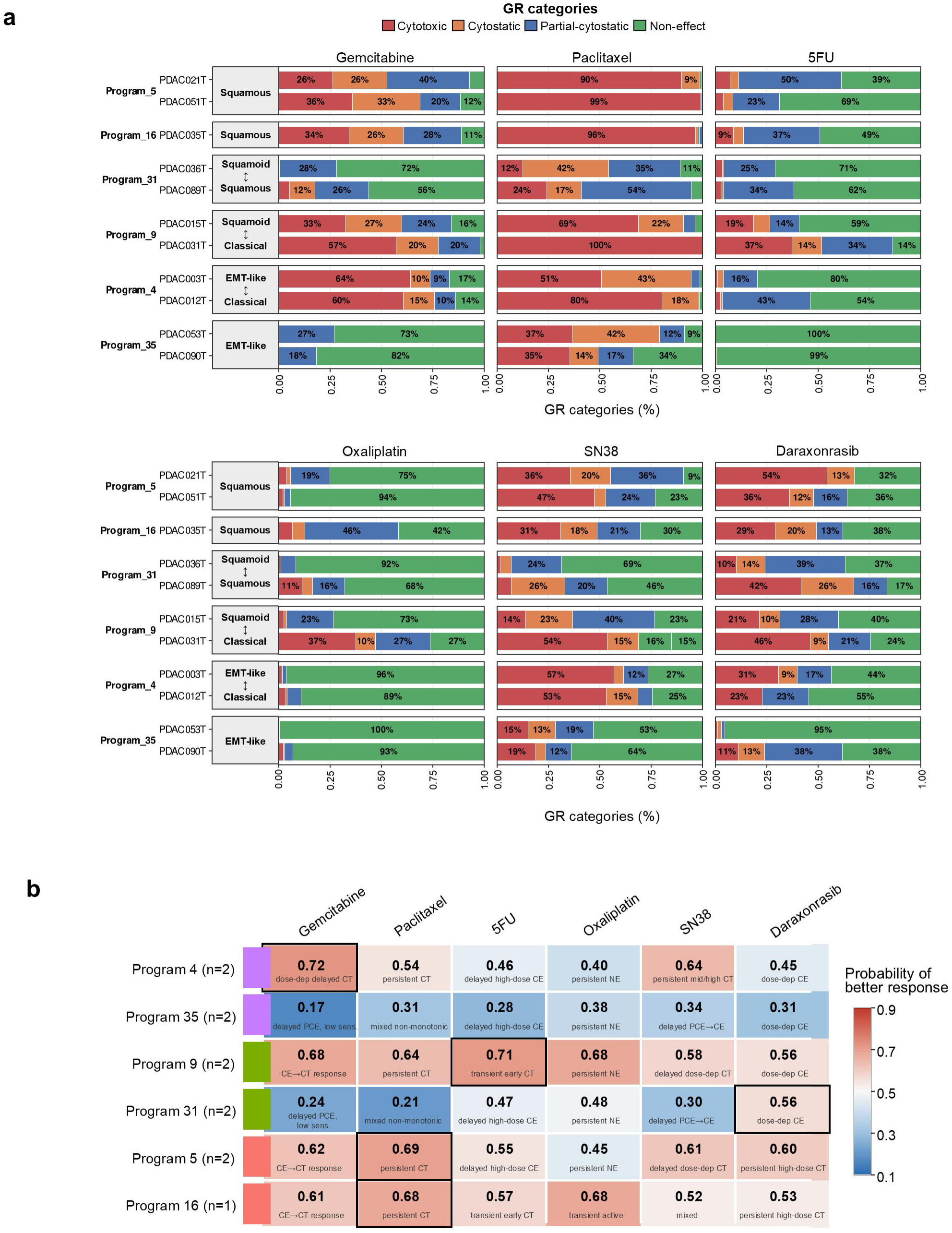
Transcriptional-program identity is associated with distinct pharmacological responses in patient-derived PDAC cultures. **a**, Growth-rate-corrected (GR) responses of 11 patient-derived PDAC cultures to gemcitabine, paclitaxel, 5-fluorouracil (5FU), oxaliplatin, SN38 and the RAS(ON) inhibitor daraxonrasib. Cultures are grouped by their dominant transcriptional program (Programs 5, 16, 31, 9, 4 and 35) and annotated with their predominant tumour-cell state or mixed-state composition. Stacked bars indicate the proportions of concentration- and time-resolved observations classified as cytotoxic (GR < 0), cytostatic (0 ≤ GR ≤ 0.25), partially cytostatic (0.25 < GR ≤ 0.75) or no effect (GR > 0.75). Percentages below 5% are omitted. GR categories describe confluence-derived growth responses rather than direct measurements of cell death. **b**, Probability of better response for each dominant program and therapeutic agent. Values represent the Mann–Whitney probability of superiority, comparing ordinal GR-response categories from cultures associated with a given program against those from all remaining cultures tested with the same drug. Response categories were ranked from no effect to partially cytostatic, cytostatic and cytotoxic, with ties contributing 0.5. Values above 0.5 indicate greater relative growth inhibition, whereas values below 0.5 indicate relative resistance. The number of cultures contributing to each program is indicated in parentheses. Text within each cell identifies the predominant response pattern derived from non-negative matrix factorisation (NMF), reflecting response timing, concentration dependence and GR category. Black outlines highlight the agent with the highest probability of better response above 0.5 for each program. No agent exceeded this threshold for Program 35. Estimates represent descriptive comparisons across repeated concentration- and time-resolved observations, not independent biological replicates or probabilities of clinical response.

Non-negative matrix factorisation (NMF) identified temporal and concentration-dependent response patterns, including early, delayed, transient, persistent and high-dose cytotoxic or cytostatic effects, alongside non-responsive profiles (Supplementary Fig. 2b). Their distribution varied across transcriptional programs and states, revealing differences in response onset, persistence and concentration dependence even among cultures sharing similar aggregate drug-response categories. To compare responses between programs, we calculated the probability of better response for cultures enriched for each program relative to the remaining cultures (Fig. 5b). PDCs enriched for Classical-associated Program 9 showed consistently favourable responses across several chemotherapies (0.64-0.71), whereas PDCs enriched for Squamous-associated Programs 5 and 16 preferentially responded to paclitaxel (0.69 and 0.68, respectively). In contrast, Program 35-enriched PDCs showed consistently low probabilities of superiority (0.17-0.38), supporting its association with a broadly refractory phenotype. Daraxonrasib displayed a distinct pharmacological profile, retaining cytotoxic activity in several Squamous- and Classical-enriched models (Fig. 5a), including those with limited responses to conventional chemotherapies, while Program 35-enriched PDCs remained comparatively resistant.

### Treatment-associated stress responses and modulation of drug sensitivity by ATF3 pharmacological induction

The increased representation of inflammatory Program 35 in treated tumours in the Hwang cohort (Extended Data Fig. 6a) prompted us to examine treatment-associated stress responses. We compared gene expression and stress-signature activity between treatment-naïve and neoadjuvant-treated tumours within each state in the Hwang cohort. Exploratory gene-expression comparisons identified treatment-associated differences in stress- and apoptosis-related genes, including ATF3, particularly in Classical and Squamoid cells (Fig. 6a). Stress-signature scores also differed by state and treatment group (Fig. 6b). Squamous cells exhibited prominent hypoxia-response activity before treatment, followed by reduced hypoxia- and DNA-damage-response scores and increased unfolded-protein-response activity after treatment. Classical cells showed increased heat-shock-response activity, while Squamoid and EMT-like populations exhibited changes in selected stress pathways.

**Figure 6.**
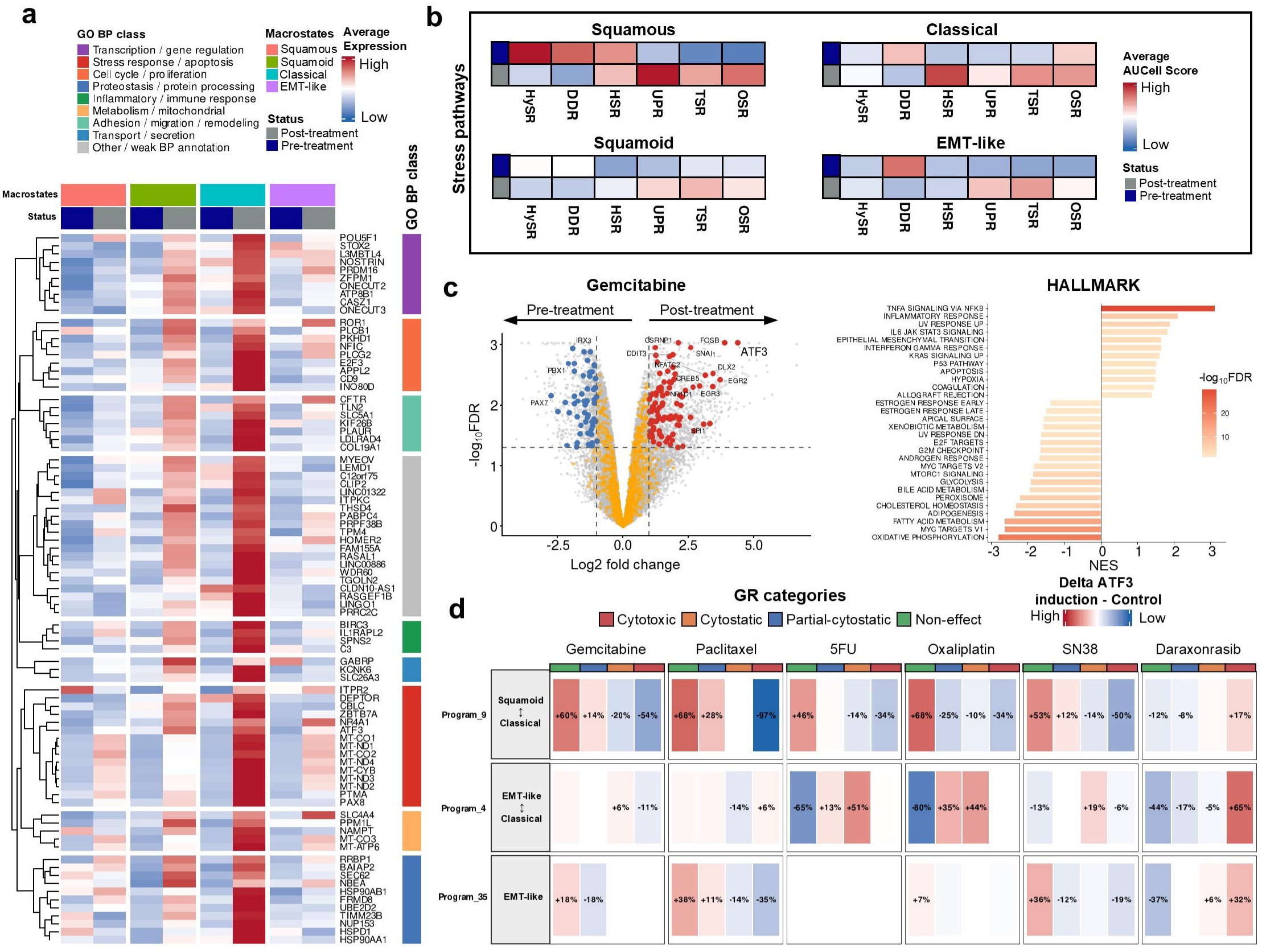
Treatment-associated stress responses and context-dependent modulation of pharmacological sensitivity in PDAC. **a**, State-specific transcriptional changes following treatment. Heatmap showing mean expression of 84 selected genes in pretreatment and post-treatment malignant nuclei within each of the four tumour-cell states (Squamous, Squamoid, Classical and EMT-like). Columns represent states subdivided by treatment status (dark blue, pretreatment; grey, post-treatment), and rows represent genes ordered by hierarchical clustering. Expression values are scaled across the eight groups. Genes are annotated according to Gene Ontology biological-process categories, including transcriptional regulation, stress response and apoptosis, proliferation, proteostasis, inflammation, metabolism, adhesion and migration, and secretion. **b**, State-specific stress-response signatures before and after treatment. Heatmaps show mean AUCell activity scores for hypoxic stress response (HySR), DNA damage response (DDR), heat-shock response (HSR), unfolded protein response (UPR), translational stress response (TSR) and oxidative stress response (OSR). Rows represent pretreatment (upper) and post-treatment (lower) samples, with colours scaled within each state. **c**, Transcriptional and pathway responses to gemcitabine exposure in patient-derived PDAC cultures. Left, volcano plot of differential gene expression after versus before treatment. Genes are positioned by log₂ fold change and −log₁₀ false discovery rate (FDR), with red indicating post-treatment enrichment and blue pretreatment enrichment. The dashed horizontal line denotes FDR = 0.05; selected differentially expressed genes, including *ATF3*, are labelled. Right, gene set enrichment analysis of MSigDB HALLMARK pathways. Bars indicate normalised enrichment scores (NES), coloured by −log₁₀ FDR, with positive values representing post-treatment enrichment. **d**, Effects of pharmacological treatment with ATF3 inducer 1 on growth-rate-corrected (GR) responses to gemcitabine, paclitaxel, 5-fluorouracil (5FU), oxaliplatin, SN38 and daraxonrasib. Three PDCs representing Program 9, Program 4 and Program 35 were analysed. For each program–drug combination, heatmaps show the percentage-point change in the frequency of each GR-response category following treatment with ATF3 inducer 1 relative to the corresponding drug-only control. Categories are cytotoxic (GR < 0), cytostatic (0 ≤ GR ≤ 0.25), partially cytostatic (0.25 < GR ≤ 0.75) and no effect (GR > 0.75). Red indicates an increase and blue a decrease in category frequency; absolute changes below 5 percentage points are not labelled. The associated state assignments are indicated on the left. GR categories reflect confluence-derived growth responses. The effects of the compound do not establish ATF3-specific causality.

To assess whether gemcitabine elicited similar stress responses in experimental models, we profiled four PDCs following treatment. Treatment increased the expression of stress-associated regulators, including ATF3, ATF4 and FOSB (Fig. 6c), accompanied by enrichment of inflammatory response, TNFα/NF-κB, IL6–JAK–STAT3, EMT and KRAS_SIGNALING_UP signatures, alongside reduced oxidative phosphorylation, fatty-acid metabolism and MYC target activity. ATF3 was selected for further investigation because its expression differed between treatment groups in patient tumours and increased after gemcitabine exposure in PDCs.

We tested whether ATF3 inducer 1 altered drug responses in three PDCs representing Programs 9, 4 and 35 (Fig. 6d; Supplementary Fig. 4). Adding ATF3 inducer 1 reduced the fraction of observations classified as cytotoxic by GR across all five chemotherapies in the Program 9-enriched PDC and for paclitaxel and SN38 in the Program 35-enriched PDC. In the latter model, gemcitabine responses shifted from partially cytostatic to no effect. In the Program 4-enriched PDC, the fraction of cytotoxic GR observations decreased for gemcitabine and SN38 but increased for paclitaxel, 5-fluorouracil and oxaliplatin. For daraxonrasib, the cytotoxic fraction increased in all three models. In the Program 35-enriched PDC, the fraction classified as no effect decreased by 37%.

## Discussion

Conventional PDAC classifications describe the classical–basal-like continuum but incompletely capture the functional diversity within predominant tumour phenotypes. Recent morpho-functional and regulatory studies have linked PDAC heterogeneity to tissue architecture, lineage regulation and metabolic organisation^23,28^. *PANCprofiler* distinguishes broad tumour-cell states from their constituent transcriptional programs, allowing drug-response differences to be examined both between and within macrostates. Overall, classical-associated Program 9 showed a concordant decrease after treatment in two cohorts and was significantly associated with patient outcomes across treatment settings and disease stages. Conversely, the Squamous macrostate was associated with higher risks of death and relapse, as well as greater transcriptional program diversity.

Recent lineage-tracing studies demonstrated spontaneous and treatment-dependent state switching in PDAC^29^, while clonal analyses implicated MYC amplification in classical-to-basal transitions^30^, highlighting complementary mechanisms of phenotypic evolution. Consistent with these findings, we observed macrostate redistribution across disease stages and following treatment, with preferential enrichment of EMT-like configurations relative to the more transcriptionally ambiguous Classical and Squamoid macrostates across independent cohorts and paired specimens.

*PANCprofiler* also provides a framework for interpreting clinical heterogeneity. Macrostate classification was associated with disease-free survival in both PRODIGE-24 treatment arms and progression-free survival in metastatic disease. Furthermore, metastatic and relapse tumours exhibited greater Squamous and EMT-like representation, while spatial analyses revealed anatomical variation in macrostates and program composition. Consistently, recent experimental studies have linked stromal interactions to EMT-associated programs, stress responses and drug tolerance^12^ , suggesting that intrinsic phenotypic organisation and tissue-specific pressures jointly shape tumour-cell composition.

Drug responses differed between cultures assigned to the same tumour-cell macrostate. Particularly, EMT-like-associated Programs 4 and 35 displayed contrasting pharmacological profiles, with Program 35 showing broad relative resistance despite sharing state identity with the more responsive Program 4. The distinct responses to daraxonrasib and conventional chemotherapies further suggest that therapeutic susceptibility depends on both functional configuration and treatment mechanism, complementing previous observations about daraxonrasib resistance^31^ .

The stress-response analyses identified ATF3 as a candidate for investigating treatment-associated changes in drug sensitivity. Previous studies connected gemcitabine persistence to senescence-like responses and KRAS signalling in PDAC ^32^ , ATF3 to chemotherapy-tolerant persisters in ovarian cancer ^33^ , and ATF3 to KRAS-driven pancreatic tumorigenesis^34^. In PDCs, gemcitabine increased ATF3 expression, while treatment with an ATF3-inducing compound attenuated chemotherapy-associated cytotoxic GR responses in selected configurations but increased the fraction of cytotoxic GR responses to daraxonrasib across all three tested models, including the initially refractory Program 35. These contrasting effects suggest that stress-associated responses may expose distinct vulnerabilities depending on therapeutic context.

Several limitations warrant consideration. The phenotypic landscape represents transcriptional cell-density organisation with cell identity ambiguity determined by entropy between macrostates. Therefore lineage-resolved studies will be necessary to distinguish phenotypic transitions from selection. The limited pharmacological panel, confluence-based measurements and incomplete representation of the tumour microenvironment warrant further validation. Genetic perturbation studies will also be important for establishing ATF3-specific mechanisms and prospective clinical studies for assessing therapeutic applications.

Together, our findings establish that *PANCprofiler* resolves tumour-cell heterogeneity across complementary transcriptional levels, revealing treatment-associated changes and program-specific therapeutic vulnerabilities.

## Methods

### Study materials and patient cohorts

PDAC specimens used to establish patient-derived models were collected at three specialist clinical centres participating in the PaCaOmics study (NCT01692873), following approval by the relevant ethics committee and written informed consent. Animal procedures were conducted in accordance with institutional guidelines at the Plateforme de Stabulation et d’Expérimentation Animale (PSEA). The bulk transcriptomic comparison included 90 patient-derived xenografts (PDXs), 44 patient-derived cultures (PDCs) and 38 patient-derived organoids (PDOs). PDCs were established from dissociated PDX tissue and maintained in serum-free ductal medium, whereas PDOs were derived from endoscopic ultrasound-guided biopsies and cultured in supplemented organoid medium. Detailed model establishment and culture procedures are provided in the Supplementary Methods.

Clinical analyses included tumour-enriched microdissected transcriptomic profiles from 46 patients, an independent longitudinal cohort of 41 patients with paired pre- and post-treatment samples, and exploratory GeoMx® (Bruker Spatial Biology, Bothell, WA, USA) digital spatial profiling (DSP) of two additional paired cases. Additional validation was performed using published transcriptomic cohorts reported by Hwang, Werba, Pei, Fraunhoffer and Chuluyan. Clinical outcome analyses included the PRODIGE-24/CCTG PA6 trial. Recurrence-site analyses were performed using specimens collected within the Gustave Roussy Cancer Profiling study (STING; NCT04932525; institutional code IGR 3196), following written informed consent for tissue sampling and genomic analyses. Cohort-specific eligibility criteria, sample processing and analytical procedures are detailed in the Supplementary Methods.

### Bulk transcriptomic characterisation

RNA from PDXs and PDCs was extracted using the miRNeasy Mini Kit and RNA from PDOs using the RNeasy Mini Kit (Qiagen). Reads were aligned using STAR or Rsubread, as appropriate to the dataset, and gene-level counts were generated with featureCounts. Human and mouse reads in PDX datasets were distinguished using SMAP. Counts were normalised using the trimmed mean of M-values (TMM) method in edgeR.

Highly variable gene sets were evaluated by principal component analysis (PCA), and unsupervised clusters were identified using k-means and cluster-validity indices implemented in NbClust. PAMG, Squamous and epithelial-to-mesenchymal transition (EMT) phenotypes were characterised using regulon analysis or single-sample gene-set enrichment analysis, as appropriate. Established PDAC subtype signatures and cross-model transcriptional correspondence were assessed by gene-set enrichment analysis. Feature selection, clustering criteria and scoring procedures are detailed in Supplementary Methods.

### Single-cell profiling and recurrent program discovery

Single-cell RNA sequencing of 41 PDCs used Evercode Whole Transcriptome v2 technology (Parse Biosciences) and Illumina NovaSeq X Plus sequencing^35^ . Reads were processed using split-pipe v1.1.1 and aligned to GRCh38.p13. Cells were retained with ≥2,000 unique molecular identifiers, 4,000–13,000 detected genes, log10(detected genes)/log10(UMIs) >0.80 and <20% mitochondrial counts. The present analysis retained 28,880 tumour cells. Seurat v5.5.0 and SCTransform were used for preprocessing. Harmony-adjusted coordinates were used exclusively for visualisation; program discovery used unintegrated expression profiles.

Independent component analysis (ICA) was performed across ten balanced subsamples using JADE through MineICA. Candidate dimensionalities from 2 to 50 components were evaluated, selecting the first solution with cophenetic correlation >0.8 relative to the input cell dendrogram. Positive and negative loadings were examined separately. Candidate signatures were evaluated for recurrence, gene overlap, STRING network coherence and Reactome enrichment. Selection reduced 460 candidate components to 117 retained components. Consolidation at Jaccard similarity ≥0.5 and inclusion of restricted coherent signatures yielded 38 candidate programs. Filtering based on the skewness of AUCell activity distributions retained 28 programs. Excluding the proliferation-associated Programs 1 and 36 left 26 non-proliferative programs for program assignment and phenotypic analyses. Original program identifiers were retained. Program annotation used pseudobulk differential expression and Gene Ontology enrichment. Supplementary Methods describe the documented selection parameters.

### Trajectory inference and tumour-cell state classification

Trajectory inference was performed using Monocle 2 with DDRTree dimensionality reduction and ordering genes defined as the union of genes from the 26 retained non-proliferative transcriptional programs. The Classical-enriched trajectory state associated with Program 20 was selected as the pseudotime root. The inferred trajectories resolved nine intermediate cell states (CS1–CS9).

The nine intermediate cell states were grouped into four tumour-cell states using consensus clustering implemented in ConsensusClusterPlus (v1.76.0). The pseudobulk of the cell states was subjected to 1,000 resampling iterations, each including 80% of items and features. Agglomerative hierarchical clustering was performed using 1 − Pearson correlation as the distance metric and Ward.D2 linkage. The optimal cluster number was evaluated using the consensus cumulative distribution function (CDF), relative changes in the area under the CDF and the proportion of ambiguous clustering (PAC), yielding four states. Consensus matrices were ordered by hierarchical clustering of 1 − consensus and visualised using ComplexHeatmap (v 2.28.0).

Relative differentiation potential was estimated using CytoTRACE 2 on log-transformed corrected expression values from the Seurat SCT assay, with higher scores indicating less differentiated phenotypes.

### Macrostate signatures and scoring across platforms

State-specific markers were identified using FindAllMarkers by comparing each state against all others, retaining positively enriched genes detected in at least 50% of cells with a log-fold change ≥1. Signatures comprised 50 genes for single-cell, single-nucleus and Visium analyses, 35 genes for bulk RNA-sequencing and 10 genes for GeoMx.

For single-cell, single-nucleus and Visium datasets, program and state activities were quantified using AUCell with the top 5% of ranked genes. Signature-specific detection thresholds were derived from random gene sets, with threshold quantiles selected by elbow analysis of unassigned profiles. Each profile was assigned to its highest-scoring supported program or macrostate or classified as not detected. Continuous activity scores were retained for descriptive analyses. Cohort-specific exceptions are detailed in the Supplementary Methods; notably, retained malignant cells in the Werba cohort were assigned to their highest-scoring macrostate without an additional state-level rejection threshold. For GeoMx, GSVA scores were standardised by state across the dataset, and profiles were assigned to the highest-scoring state when its standardised score exceeded zero; otherwise, they were classified as not detected.

Bulk RNA-sequencing datasets were classified using a nearest-centroid approach based on 35 genes per state. Genes detected in fewer than 10 samples or exhibiting zero variance were excluded, and expression was z-scored by gene within each cohort. Spearman correlations between each sample’s standardised expression profile and binary state signatures were calculated across the union of signature genes. Correlation scores were standardised by state across samples, and each sample was assigned to the highest-scoring state, without a not-detected category. Classification confidence was assessed using the difference between the two highest unstandardised correlations. Because both expression scaling and score standardisation were cohort-dependent, datasets were analysed independently without pooling, with approximately 40 samples required for stable scaling. All assignments therefore represent relative enrichment within their respective datasets.

### Density landscape reconstruction

The phenotypic landscape was reconstructed from PDC single-cell transcriptomes using 3,000 highly variable genes selected by binned standardised dispersion. Principal component analysis (PCA) was performed on centred and scaled expression data using irlba (40 components). Cell density across PC1-PC2 was estimated using a 220 × 220 two-dimensional histogram, smoothed with a Gaussian kernel (σ = 4 bins; truncation at 4σ) and transformed into a density-derived quasi-potential, U = −ln(P/Pmax), with a minimum of zero.

State-specific valley bottoms were defined as the modes of separate weighted two-dimensional kernel density estimates. Valleys were connected in the order Squamoid → Classical → EMT-like → Squamous using Dijkstra’s algorithm on an eight-connected grid. Edge costs were defined as the mean quasi-potential of adjacent nodes multiplied by their Euclidean separation. Paths were restricted to an occupancy mask generated by Gaussian smoothing of the binary cell-occupancy grid (σ = 2 bins; threshold 10⁻⁴). Cumulative path length (PC units) defined the horizontal coordinate, and the maximum quasi-potential along each segment identified its saddle. Straight-line cuts were calculated for comparison.

### Macrostate-ambiguity entropy and program activity

Macrostate ambiguity was quantified using Shannon entropy of AUCell activities derived from four 50-gene macrostate signatures. Non-negative scores were normalised to sum to one, yielding relative activities pₘ, from which entropy was calculated as H = −Σpₘln(pₘ) (range 0 - ln 4). Normalised entropy (J = H/ln 4) and the difference between the two highest relative activities were also calculated.

Entropy profiles along the landscape cut were obtained by Nadaraya-Watson Gaussian kernel smoothing (bandwidth 2.0 PC units), with 95% confidence intervals estimated from 400 culture-level bootstrap resamples. Quasi-potential values were sampled directly along the reconstructed path. Transcriptional-program activity was summarised as mean AUCell scores within 1.6-PC-unit bins, excluding bins containing fewer than 20 cells, and z-scored across bins. Programs were grouped by associated macrostate, with cell-cycle programs displayed separately.

Because entropy and quasi-potential were positively correlated (Spearman ρ ≈ 0.64–0.68), and adjustment for quasi-potential eliminated the valley–saddle entropy contrast, entropy was interpreted as a related measure of transcriptional assignment ambiguity rather than independent evidence of landscape organisation.

### Density-derived barriers between macrostates

Pairwise macrostate barriers were calculated using the minimax bottleneck criterion. For each macrostate pair, the separating saddle was defined as the minimum quasi-potential threshold at which their valley bottoms became connected within the occupied grid. This threshold was identified by bisection over unique quasi-potential values using eight-connected component labelling.

For each ordered pair A → B, the outward barrier was calculated as ΔUout = Usaddle(A,B) – Uwell(A), with the reverse barrier calculated analogously from B to A. Barriers were expressed in natural-log density units and ranked by increasing outward cost. Robustness was evaluated using 200 culture-level bootstrap resamples, reconstructing the density surface, occupancy mask and pairwise barriers for each iteration. Ninety-five per cent bootstrap intervals were calculated for valley depths and signed barrier asymmetries, alongside the proportion of resamples preserving their direction.

### Transcription factor activity inference and state-specific regulatory profiles

Transcription factor (TF) activity was inferred in 25,878 cells from 41 patient-derived PDAC cultures using CollecTRI^24^ regulons and the univariate linear model (ULM) implemented in R following the decoupler framework (v2.3.1). Expression data were normalised to 10,000 counts per cell and log1p-transformed where required. Genes detected in fewer than 2% of cells were excluded. CollecTRI interactions were restricted to expressed targets, retaining 771 TFs with at least five detected targets. Activity scores corresponded to the t-statistic of the regression between gene expression and signed regulon weights.

Macrostate-specific activity was estimated using within-culture contrasts, retaining macrostates represented by at least 25 cells and cultures containing at least two qualifying macrostates. For each TF, mean activity within a macrostate was compared with the average activity across the other qualifying macrostates, using cultures as independent biological replicates. Differences were tested using two-sided Wilcoxon signed-rank tests, with Benjamini–Hochberg correction across 771 TFs within each macrostate. Up to 12 TFs per macrostate were selected for visualisation based on the largest absolute activity differences.

### Treatment-associated phenotypic changes and spatial analyses

Treatment-associated changes in macrostate and transcriptional-program composition were assessed using independent treatment-naïve and treated patient groups from the Hwang single-nucleus and Werba single-cell cohorts. Malignant-cell identification and filtering followed cohort-specific procedures detailed in the Supplementary Methods. Macrostate and program proportions were calculated at the patient level, and phenotypic diversity was quantified using Shannon entropy and Pielou evenness. Comparisons employed two-sided Wilcoxon rank-sum tests, while differential program abundance was assessed using propeller with empirical-Bayes variance moderation and Benjamini–Hochberg false-discovery-rate correction.

Longitudinal analyses included 46 pretreatment and 62 post-treatment profiles from 41 patients, with some patients contributing multiple specimens per time point. Predominant macrostates were defined by the highest observed frequency at each time point. After excluding ambiguous assignments, 32 patients were retained for predominant-macrostate composition and transition analyses, including Cramér’s V. Profile-level macrostate probabilities were modelled using Bayesian categorical mixed-effects regression in brms, with treatment as a fixed effect and patient as a random intercept. Posterior differences between post-treatment and pretreatment probabilities were summarised using medians and 95% credible intervals. Exploratory GeoMx analyses applied the same framework to PanCK-positive regions from two paired patients.

Spatial analyses of the Pei and Min et al. Visium cohort included 65,543 tumour-associated spots from 48 specimens across 13 patients, with independent patients in the treatment groups. Macrostate and program scores were calculated following sample-specific SCTransform normalisation. Spot-level composition was summarised by specimen and anatomical site, without treating individual spots as single malignant cells. Within-patient anatomical heterogeneity was assessed using Cramér’s V. Additional cohort-specific comparisons and analytical procedures are detailed in the Supplementary Methods.

### Clinical outcome analyses

Survival associations were evaluated using Kaplan-Meier estimates and log-rank tests, stratified by predominant tumour macrostate and analysed separately by cohort and treatment arm. Endpoints included disease-free survival (DFS) and cancer-specific survival (CSS) in PRODIGE-24/CCTG PA6, and overall survival (OS) and progression-free survival (PFS) in the advanced gemcitabine-treated Fraunhoffer et al. cohort. Endpoint definitions and censoring followed the respective cohort protocols.

In the Hwang cohort, associations between pretreatment state proportions and PFS or OS were assessed using separate univariable Cox proportional-hazards models. Proportions of nucleus of each macrostate were modelled continuously on a 0-1 scale, with hazard ratios representing a one-unit increase in state proportion. Patients with missing data were excluded from the corresponding analyses. Associations between state composition and clinical follow-up categories were evaluated at the patient level. Macrostate distributions across disease stages and recurrence sites were compared using Pearson’s chi-squared tests.

### Proteomic profiling

The 11 PDC models selected for pharmacological profiling underwent proteomic analysis with three biological replicates. Proteins were concentrated by gel electrophoresis and digested with trypsin. Peptides were analysed by data-independent acquisition on an Orbitrap Astral mass spectrometer coupled to an Evosep Eno system. DIA-NN v2.2 was used for identification and quantification against the human UniProt database, with 1% precursor false discovery rate and retention-time-dependent cross-run normalisation. Label-free intensities were obtained using DIAgui. The protein profiles were visualised by PCA. Experimental and acquisition details are provided in Supplementary Methods.

### Pharmacological profiling and probability of better response

Eleven PDCs, representing distinct transcriptional programs and macrostates, were seeded at 750 cells per well in 384-well plates and exposed to six-point concentration ranges of gemcitabine, paclitaxel, 5-fluorouracil, oxaliplatin, SN38 or daraxonrasib. Experiments comprised two biological replicates, with three technical replicate wells per drug condition and six control wells per experiment. IncuCyte imaging monitored confluence and cytotoxicity from days 2 to 7. Confluence was normalised to baseline values, smoothed using a Savitzky–Golay filter and converted into growth-rate-corrected (GR) measurements relative to untreated controls. Responses were classified as cytotoxic (GR < 0), cytostatic (0 ≤ GR ≤ 0.25), partially cytostatic (0.25 < GR ≤ 0.75) or no effect (GR > 0.75). Category frequencies summarised concentration- and time-dependent response patterns.

Non-negative matrix factorisation (NMF) was applied independently to each drug’s non-negative pharmacological features using the Brunet algorithm. Ranks 2-6 were evaluated with 20 initialisations per rank, followed by 200 initialisations for the final models. Retained ranks were two for 5-fluorouracil, oxaliplatin and daraxonrasib, three for gemcitabine and paclitaxel, and four for SN38. NMF coefficients were normalised within each PDC, and response patterns were characterised according to timing, concentration dependence and response category.

To compare pharmacological sensitivity between transcriptional configurations, response categories were converted into ordinal scores reflecting increasing growth inhibition: no effect (0), partially cytostatic (1), cytostatic (2) and cytotoxic (3). For each drug, the probability of better response was calculated as the Mann-Whitney probability of superiority, comparing observations from cultures assigned to a given macrostate or dominant program with those from all remaining cultures. The statistic was calculated as (Rₓ − nₓ(nₓ + 1)/2)/(nₓnᵧ), where Rₓ is the midrank sum for the group of interest and nₓ and nᵧ are the respective numbers of observations. Values above 0.5 indicated greater growth inhibition in the group of interest, whereas values below 0.5 indicated relative resistance; ties contributed 0.5. Calculations were performed independently for each drug, allowing comparison of relative response patterns without directly comparing drug potency.

Cultures were classified according to their single-cell macrostate composition, with a hybrid designation when the second most abundant macrostate represented at least 5% of cells, and according to the transcriptional program with the highest dominance margin. Comparisons were restricted to groups with available observations in both the group of interest and the remaining cultures. A complementary binary analysis classified cytostatic and cytotoxic observations as responses and yielded the same group ordering. The explanatory performance of macrostate versus dominant-program classification was compared using adjusted R² from ordinal response scores for each drug. Probability-of-superiority estimates were reported as descriptive effect sizes without multiplicity adjustment. Because observations were pooled across concentrations and time points within a limited culture panel, these estimates were not interpreted as independent biological replicates or probabilities of patient response. Additional experimental procedures and NMF parameters are detailed in the Supplementary Methods.

### Treatment-associated stress and pharmacological perturbation

Exploratory treatment-associated gene-expression comparisons in the Hwang et al. cohort used Seurat’s FindAllMarkers. Expression of 84 selected genes was averaged across malignant nuclei within each state and treatment group, standardised by gene and annotated using Gene Ontology terms with manual curation. Stress-signature scores were similarly summarised as pooled nucleus-level averages.

Four PDCs were exposed to 1 µM gemcitabine for 72 h for RNA sequencing. Reads were aligned using Rsubread and counted using featureCounts. Differential expression used limma–voom with treatment condition and PDC identity as fixed effects; Hallmark enrichment used fgsea. Pharmacological perturbation used ATF3 inducer 1 at 50 µM together with the six anticancer agents in PDAC031T (Program 9), PDAC003T (Program 4) and PDAC090T (Program 35). Untreated and inducer-only controls were included. Changes in GR-category representation were expressed as percentage-point differences relative to the corresponding condition without inducer. The compound-based experiment was not interpreted as a gene-specific causal test of ATF3.

### Statistical analysis

Statistical analyses were performed at the appropriate biological level, with patients as independent units for clinical comparisons and patient-derived cultures as biological replicates for experimental analyses. Technical replicate wells and repeated measurements were not treated as independent biological replicates. Two-group comparisons used two-sided Wilcoxon rank-sum tests, whereas paired within-culture transcription factor activity differences were assessed using two-sided Wilcoxon signed-rank tests. Associations with clinical follow-up categories were evaluated using Kruskal–Wallis tests and post hoc comparisons where applicable. Categorical distributions were compared using Pearson’s chi-squared tests, with Cramér’s V used to quantify association strength.

Differential transcriptional-program abundance was assessed using propeller with empirical-Bayes variance moderation. Survival analyses employed Kaplan–Meier estimates, log-rank tests and univariable Cox proportional-hazards models, as appropriate. Longitudinal state probabilities were analysed using Bayesian categorical mixed-effects models with patient-level random intercepts, reporting posterior medians and 95% credible intervals. Landscape uncertainty was evaluated by culture-level bootstrap resampling (400 iterations for entropy profiles and 200 for density-derived barriers), with 95% bootstrap intervals. Benjamini–Hochberg correction was applied within the predefined multiple-testing families.

Pharmacological response categories and probabilities of superiority were analysed descriptively across concentration- and time-resolved measurements. Differences in explanatory performance between state and program classifications were evaluated using adjusted R². Nucleus-level gene expression and stress-response scores were summarised descriptively unless otherwise specified.

## Data availability

The single-cell RNA-sequencing dataset analysed here is publicly available in ArrayExpress under accession E-MTAB-16856. The mass spectrometry proteomics data have been deposited in the ProteomeXchange Consortium via the PRIDE partner repository under the dataset identifier PXD085995. The remaining clinical and transcriptomic data generated and/or analysed during this study are available from the corresponding author on reasonable request, subject to applicable ethical, patient-confidentiality and data-protection restrictions.

## Code availability

Code used for the analyses reported in the present study is available at Zenodo (doi: 10.5281/zenodo.24709754).

## Acknowledgements

This work was supported by the Institut National du Cancer (INCa; grant numbers 2018-078, 2018-079, and 2019-037), Cancéropôle PACA, the Amidex Foundation, the ARC Foundation for Cancer Research, the Eurêka Foundation, the ARARD Foundation, and the Institut National de la Santé et de la Recherche Médicale (INSERM). The funders had no role in study design, data collection, analysis or interpretation, manuscript preparation, or the decision to submit the work for publication. Proteomics experiments were performed by Marseille Proteomics (marseille-proteomique.univ-amu.fr), which is supported by IBISA (Infrastructures Biologie Santé et Agronomie), Plateforme Technologique Aix-Marseille, the Cancéropôle PACA, the Provence-Alpes-Côte d’Azur Region, the Institut Paoli-Calmettes, the French National Cancer Institute (INCa), the European Regional Development Fund (FEDER), Ligue Nationale Contre le Cancer and the French Plan Cancer. This work was supported by the French Research Network against Pancreatic Adenocarcinoma (FRAP), funded by the French National Cancer Institute (INCa) through the Research Network of Excellence program (grant number INCA2024-016 LABREXCMP FRAP).

## Author contributions

N.D. and J.L.I. established the broader research program. N.D. and N.F. jointly conceptualized the study, designed the experiments, and supervised its execution. N.D. secured funding and coordinated access to patient cohorts and experimental resources. N.F. conceived the specific scientific questions and developed the computational framework, performed the bioinformatic and statistical analyses, and co-supervised V.C. together with N.D. V.C. performed the in vitro experiments. J.A.-B. contributed technical expertise and helped design the in vitro assays. J.R. managed the biobank and coordinated the provision of biological materials. N.R.-R. performed spatial transcriptomic profiling. S.A., L.C. and C.F. performed mass spectrometry-based proteomic profiling. B.C. contributed clinical cohorts, scientific expertise and interpretation of the findings. D.J.R., L.M., T.C., R.N., J.C. and P.H. contributed access to the PRODIGE-24 cohort and associated data. A.B. contributed the cohort of tumour specimens collected at relapse. A.M. contributed single-cell and spatial transcriptomic datasets. R.N. and P.H. also contributed to scientific discussions and interpretation. N.D. and N.F. interpreted the findings and wrote and revised the manuscript. All authors reviewed and approved the final manuscript.

## Extended Data legends

**Extended Data Figure 1.**
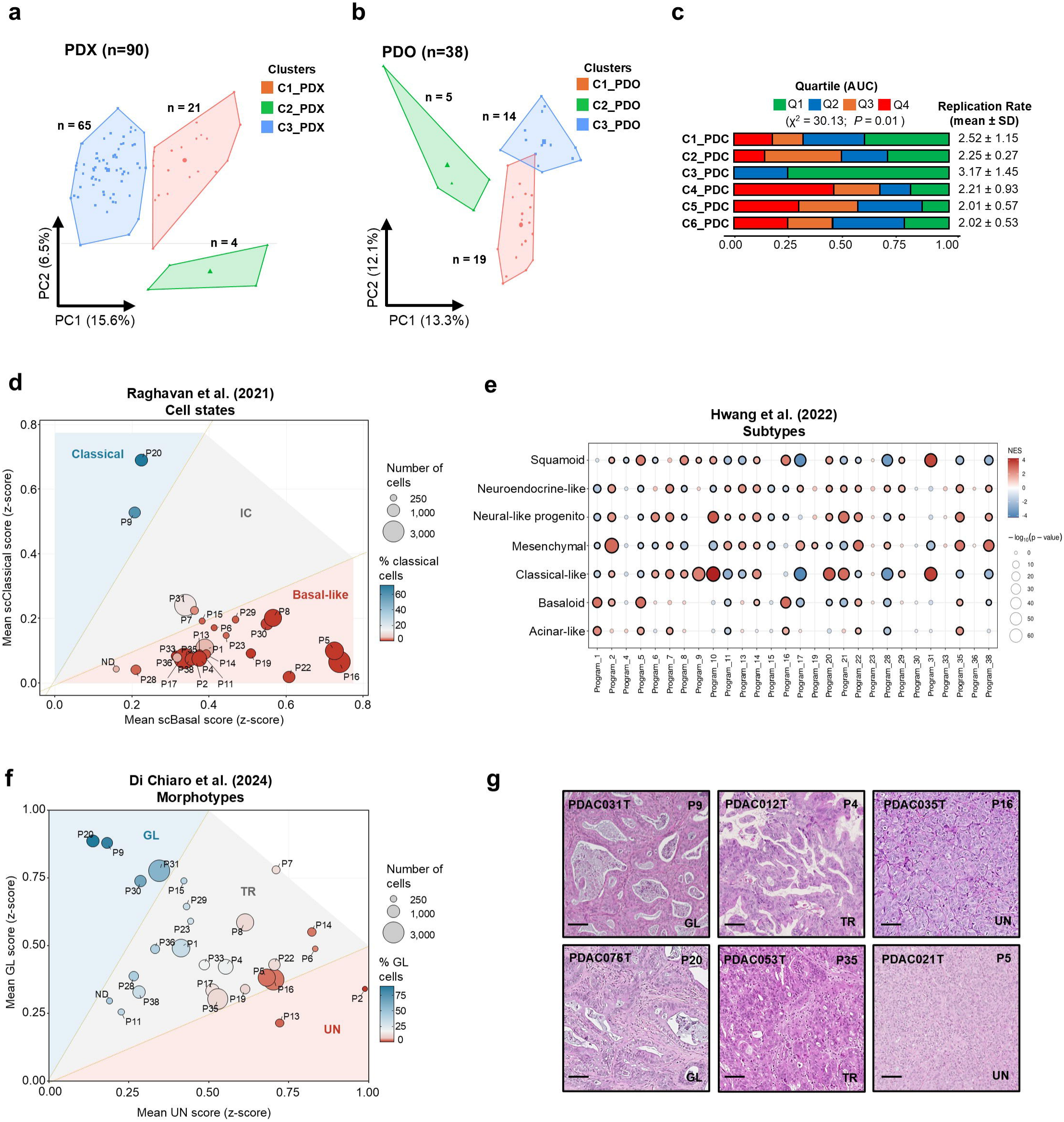
Independent transcriptional clustering of PDOs and PDXs and correspondence with established PDAC classifications. **a**, PCA of bulk PDX transcriptomes (n = 90; PC1, 15.6% of variance; PC2, 6.5%), coloured by three independently identified transcriptional clusters (C1_PDX, n = 21; C2_PDX, n = 4; C3_PDX, n = 65). Polygons indicate cluster convex hulls and symbols indicate centroids. **b**, As in **a**, for PDO transcriptomes (n = 38; PC1, 13.3%; PC2, 12.1%; C1_PDO, n = 19; C2_PDO, n = 5; C3_PDO, n = 14). **c**, Distribution of PDCs across quartiles of drug sensitivity, measured by area under the dose–response curve (AUC; Q1, most sensitive; Q4, most resistant), within each of the six PDC clusters (χ² = 30.13, P = 0.01). Values on the right indicate cluster replication rates (mean ± s.d.). **d**, Correspondence between recurrent transcriptional programs and the single-cell classification of Raghavan *et al.* (2021). Each point represents a program positioned by the mean scBasal and scClassical z-scores of its assigned cells. Point size represents cell number and colour indicates the proportion classified as classical. Shaded regions distinguish classical, intermediate co-expressor (IC) and basal-like phenotypes; ND indicates unassigned cells. **e**, GSEA of the single-cell PDAC signatures described by Hwang *et al.*, acinar-like, basaloid, classical-like, mesenchymal, neural-like progenitor, neuroendocrine-like and squamoid across the 28 retained transcriptional programs. Dot colour indicates NES and size indicates −log₁₀ P value. **f**, Correspondence between recurrent programs and the morphofunctional classification of Di Chiaro *et al.* (2024). Programs are positioned by their mean undifferentiated (UN) and glandular (GL) signature z-scores. Shaded regions distinguish glandular (GL), transitional (TR) and undifferentiated (UN) morphologies; point colour indicates the proportion of GL-classified cells. **g**, Representative haematoxylin and eosin sections of PDXs associated with Programs 9, 4, 16, 20, 35 and 5, annotated according to their corresponding morphotypes (GL, TR or UN), illustrating histological features associated with distinct transcriptional programs. Scale bars = 100 μm.

**Extended Data Figure 2.**
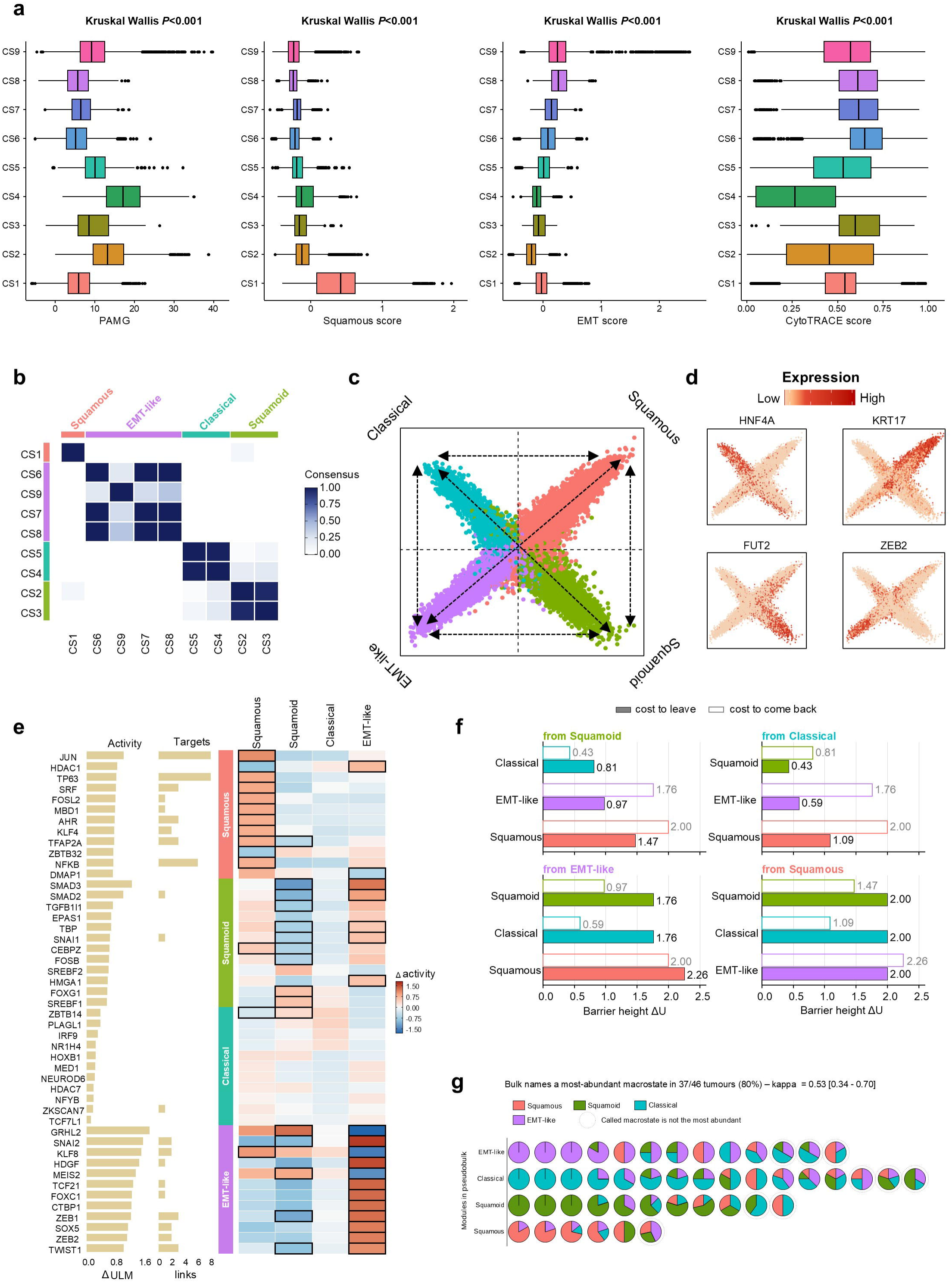
Characterisation of intermediate cell states, the four tumour-cell states and the density-derived landscape. **a**, Distributions of the pancreatic adenocarcinoma molecular gradient (PAMG), squamous signature score, epithelial–mesenchymal transition (EMT) score and CytoTRACE 2 differentiation-potential score across nine intermediate cell states (CS1-CS9). Kruskal–Wallis P < 0.001 for each comparison. Boxes indicate medians and interquartile ranges, whiskers extend to 1.5 times the interquartile range, and points represent outliers. **b**, Consensus-clustering matrix showing the grouping of nine intermediate cell states into four tumour-cell states: Squamous, EMT-like, Classical and Squamoid. Colour indicates the proportion of resampling iterations in which each pair of states was assigned to the same cluster. **c**, Two-dimensional representation of state signature composition. Coordinates reflect contrasts between the four state scores, with each arm corresponding to increasing relative representation of a state signature. Dashed lines mark balanced score contrasts, and arrows indicate the direction of increasing relative signature predominance. **d**, Expression of representative state-associated markers *HNF4A* (Classical), *KRT17* (Squamous), *FUT2* (Squamoid) and *ZEB2* (EMT-like) projected onto the representation in **c**. **e**, Inferred transcription-factor (TF) activity across states. Activity was estimated using univariate linear modelling (ULM) of signed CollecTRI regulons and compared within patient-derived cultures. Left, magnitude of the state-specific activity contrast (|ΔULM|) and number of documented regulon interactions with the corresponding 35-gene state signature. Right, activity differences for selected TFs across all four states. TFs were selected according to their largest absolute activity difference (adjusted *P*<0.20), and outlined heatmap cells indicate adjusted *P*<0.10. Activity estimates represent regulon-based associations rather than experimentally validated regulatory dependencies. **f**, Pairwise density-derived barrier heights between states, calculated using the minimax bottleneck criterion. For each ordered state pair, the filled bar indicates the difference between the shared separating saddle and the source state’s density mode (cost to leave), whereas the open bar indicates the corresponding difference relative to the destination state (return cost). Values are expressed in natural-log density units. Differences between outward and return barriers reflect relative valley depths and do not independently establish directional cellular transitions. **g**, Agreement between bulk transcriptomic state assignments and the most abundant state identified across microdissected regions of the corresponding tumour. Each pie represents the regional state composition of one tumour, grouped by its bulk assignment. Concordance was observed in 37 of 46 tumours (80%; Cohen’s κ = 0.53, 95% CI 0.34–0.70); unfilled pies indicate discordant cases.

**Extended Data Figure 3.**
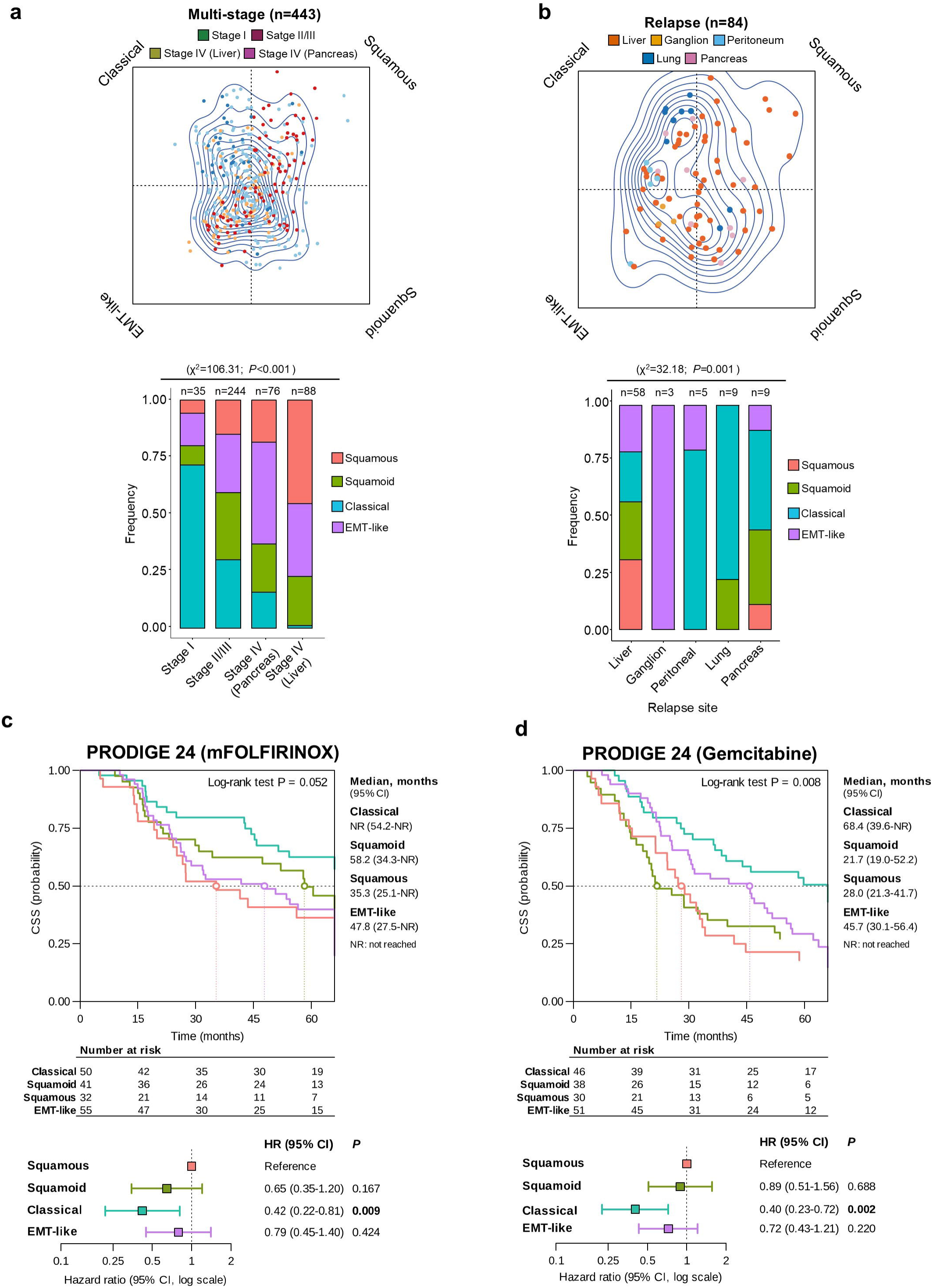
State composition across disease stages and relapse sites and cancer-specific survival in PRODIGE-24. **a**, Distribution of bulk PDAC transcriptomes across disease stages in the four-state space. Top, samples are coloured by disease stage, with contours indicating the overall density distribution. Bottom, relative state composition by stage (stage I, n = 35; stage II/III, n = 244; stage IV pancreas, n = 76; stage IV liver, n = 88; Pearson’s χ² = 106.31, P < 0.001). **b**, As in **a**, for 84 relapse specimens grouped by anatomical site (liver, n = 58; ganglion, n = 3; peritoneum, n = 5; lung, n = 9; pancreas, n = 9; Pearson’s χ² = 32.18, *P*=0.001). **c**, Cancer-specific survival (CSS) in the mFOLFIRINOX arm of PRODIGE-24/CCTG PA6, stratified by predominant state (log-rank *P*=0.052). Kaplan–Meier curves are shown with median CSS and 95% confidence intervals, numbers at risk and Cox proportional-hazards estimates using Squamous as reference. **d**, As in **c**, for the gemcitabine arm (log-rank *P*=0.008). NR, not reached.

**Extended Data Figure 4.**
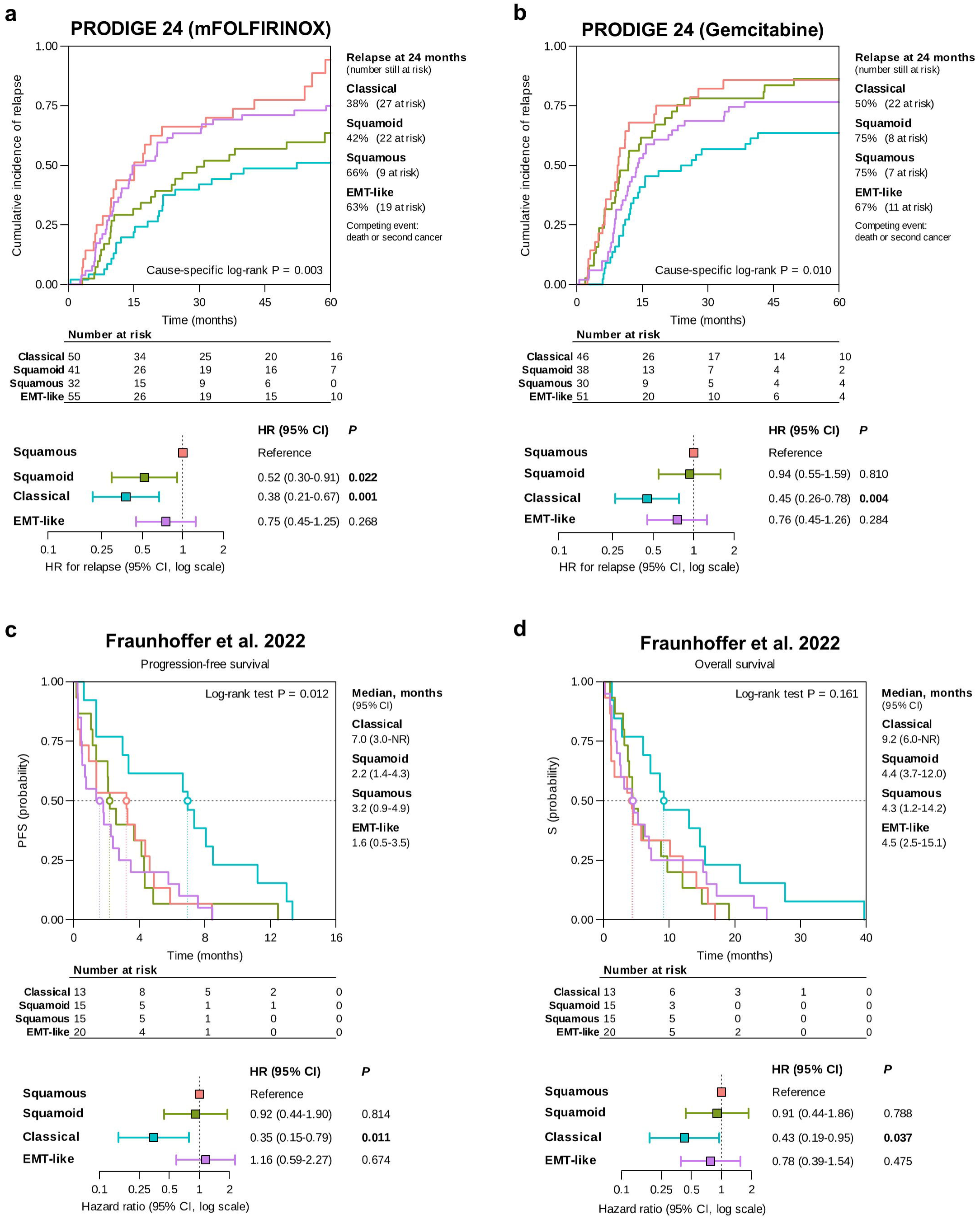
State-associated relapse incidence in PRODIGE-24 and survival associations in an independent metastatic-PDAC cohort. **a**, Cumulative incidence of relapse in the mFOLFIRINOX arm of PRODIGE-24/CCTG PA6, stratified by predominant state, with death and second primary cancer treated as competing events. The reported cause-specific log-rank comparison yielded P = 0.003. Relapse incidence at 24 months, numbers at risk and cause-specific Cox hazard ratios with 95% confidence intervals are shown, using Squamous as reference. **b**, As in **a**, for the gemcitabine arm (cause-specific log-rank *P*=0.010). **c**, Progression-free survival (PFS) in the independent metastatic-PDAC cohort reported by Fraunhoffer *et al.* (2023), stratified by predominant state (log-rank *P*=0.012). Kaplan–Meier estimates are shown with median PFS and 95% confidence intervals, numbers at risk and Cox hazard ratios using Squamous as reference. **d**, As in **c**, for overall survival (OS; log-rank P = 0.161). NR, not reached.

**Extended Data Figure 5.**
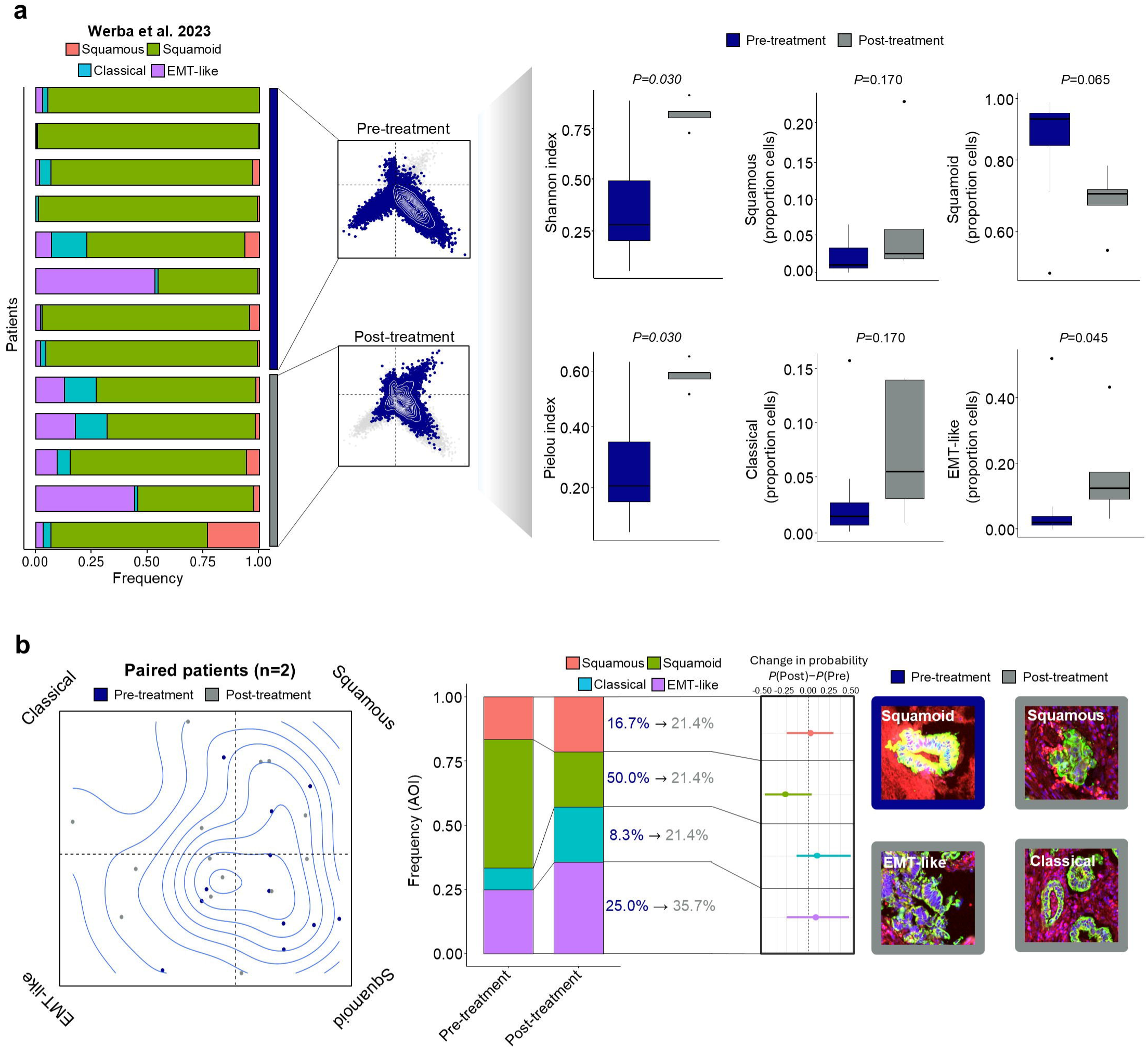
Independent single-cell validation and exploratory spatial analysis of treatment-associated state redistribution. **a**, State composition and diversity in the independent Werba *et al.* (2023) single-cell cohort. Left, proportions of malignant cells assigned to each state within individual tumours, grouped by treatment status, with corresponding density distributions in state space. Right, patient-level Shannon diversity (*P*=0.030), Pielou evenness (*P*=0.030) and state proportions: Squamous (*P*=0.170), Squamoid (*P*=0.065), Classical (*P*=0.170) and EMT-like (*P*=0.045). Boxes indicate medians and interquartile ranges, whiskers extend to 1.5 times the interquartile range, and points represent outliers. *P* values were calculated using two-sided Wilcoxon rank-sum tests. **b**, Exploratory GeoMx spatial transcriptomic analysis of paired pretreatment and post-treatment specimens from two patients. Left, distribution of PanCK-positive areas of illumination (AOIs) in state space, coloured by treatment status, with contours indicating overall density. Centre, relative state composition of AOIs before and after treatment. Centre right, posterior changes in state probabilities estimated using Bayesian categorical mixed-effects regression with patient-level random intercepts; points indicate posterior medians and horizontal lines 95% credible intervals. Right, representative AOIs assigned to Squamoid, Squamous, EMT-like and Classical states, with border colours indicating pretreatment (dark blue) or post-treatment (grey) sampling.

**Extended Data Figure 6.**
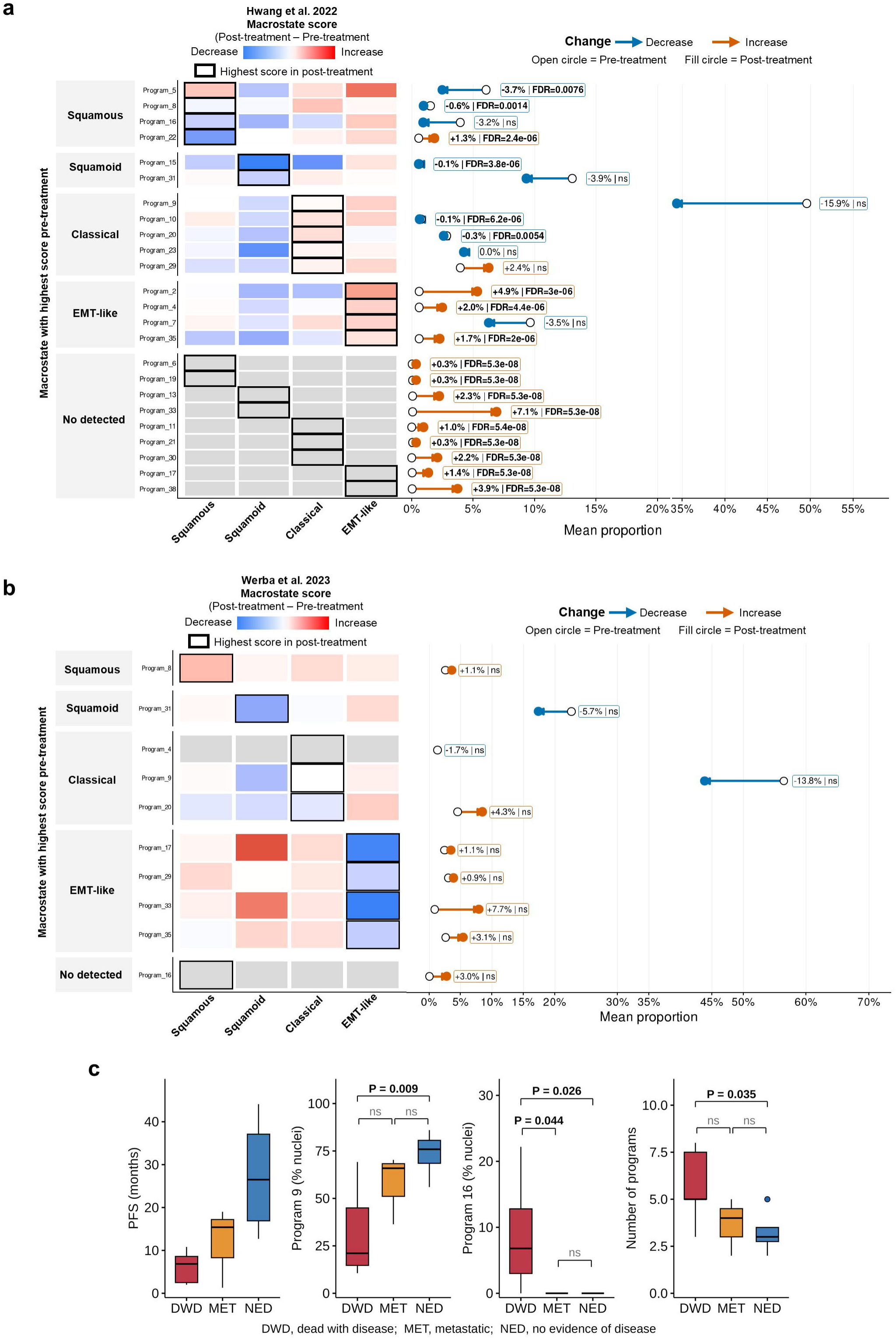
Treatment-associated transcriptional-program remodelling and relationships with clinical status. **a**, Changes in transcriptional-program composition in the Hwang *et al.* (2022) single-nucleus cohort. Left, heatmap showing differences in state signature scores between post-treatment and pretreatment samples for each program. Programs are grouped according to their highest-scoring state before treatment; black outlines indicate the highest-scoring state after treatment. Programs without a detected pretreatment state assignment are grouped separately (grey). Right, mean proportions of malignant nuclei assigned to each program before (open circles) and after (filled circles) treatment. Arrows indicate changes in program abundance, with blue denoting decreases and orange increases. Labels indicate absolute percentage-point differences and Benjamini-Hochberg-adjusted *P* values from propeller analyses with empirical-Bayes variance moderation; ns, not significant. **b**, Corresponding analyses in the independent Werba *et al.* (2023) single-cell cohort, displayed as in **a**. **c**, Association between transcriptional-program activity and clinical follow-up status. Boxplot showing proportion of nucleus from patients who died with disease (DWD), had metastatic disease (MET) or had no evidence of disease (NED). Pairwise comparisons were performed using Dunn’s test after Kruskal-Wallis test.

**Extended Data Figure 7.**
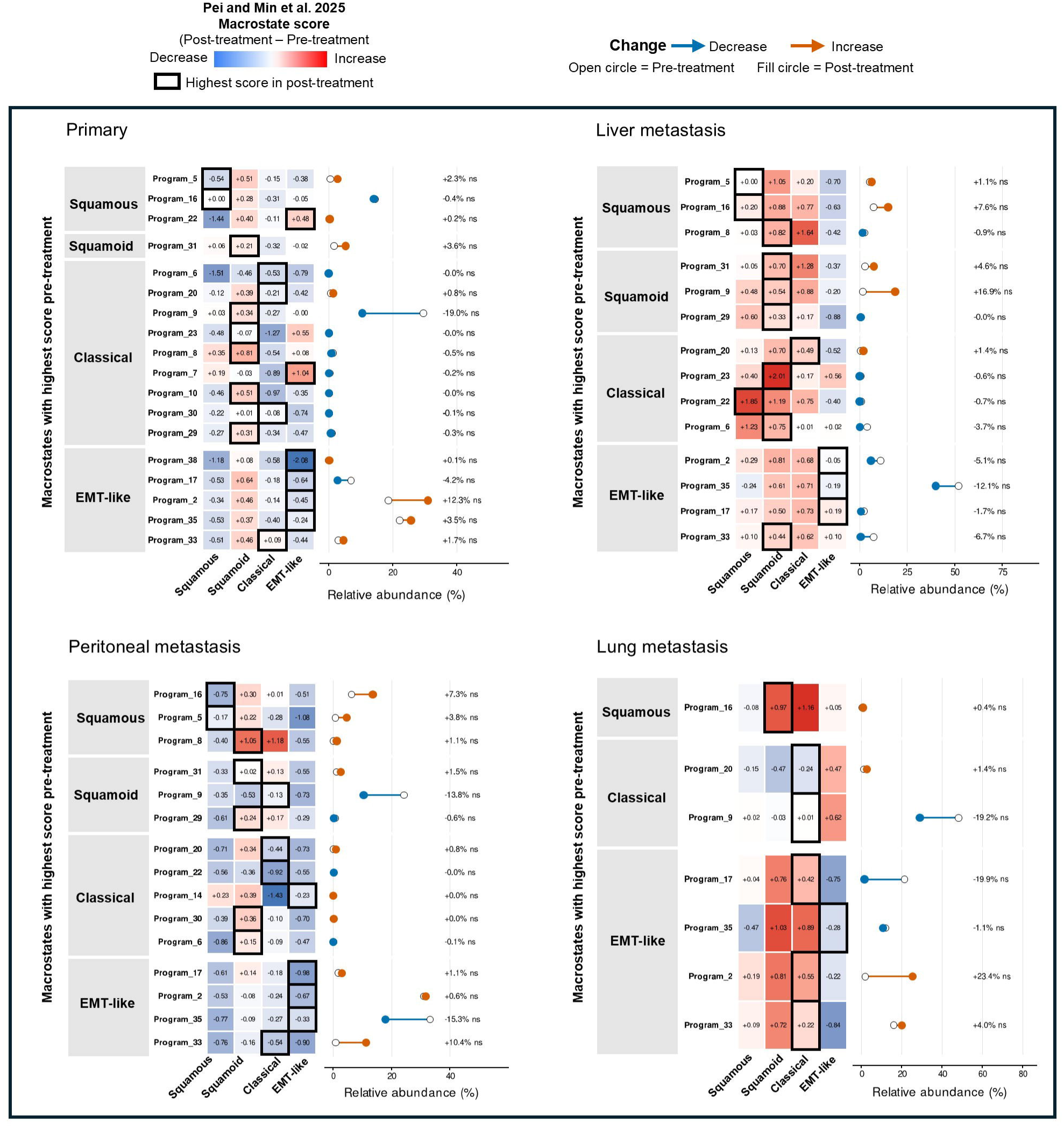
Anatomical variation in treatment-associated transcriptional-program composition in spatial transcriptomes. Transcriptional-program composition across 48 Visium samples from 13 patients with advanced PDAC, stratified by anatomical site (primary tumour, liver, peritoneal and lung metastases) and treatment status. Within each site, heatmaps show differences in state signature scores between treated and treatment-naïve specimens (treated minus treatment-naïve), with programs grouped according to their highest-scoring state in treatment-naïve specimens. Numerical values indicate score differences, and black outlines identify the highest-scoring state in treated specimens. Right, relative abundance of tumour-associated spots assigned to each program in treatment-naïve (open circles) and treated (filled circles) specimens. Arrows indicate decreases (blue) or increases (orange), with labels reporting absolute percentage-point changes. No program-level differences remained significant after Benjamini–Hochberg correction (ns, not significant).

## Supplementary figure legends

**Supplementary Figure 1.**
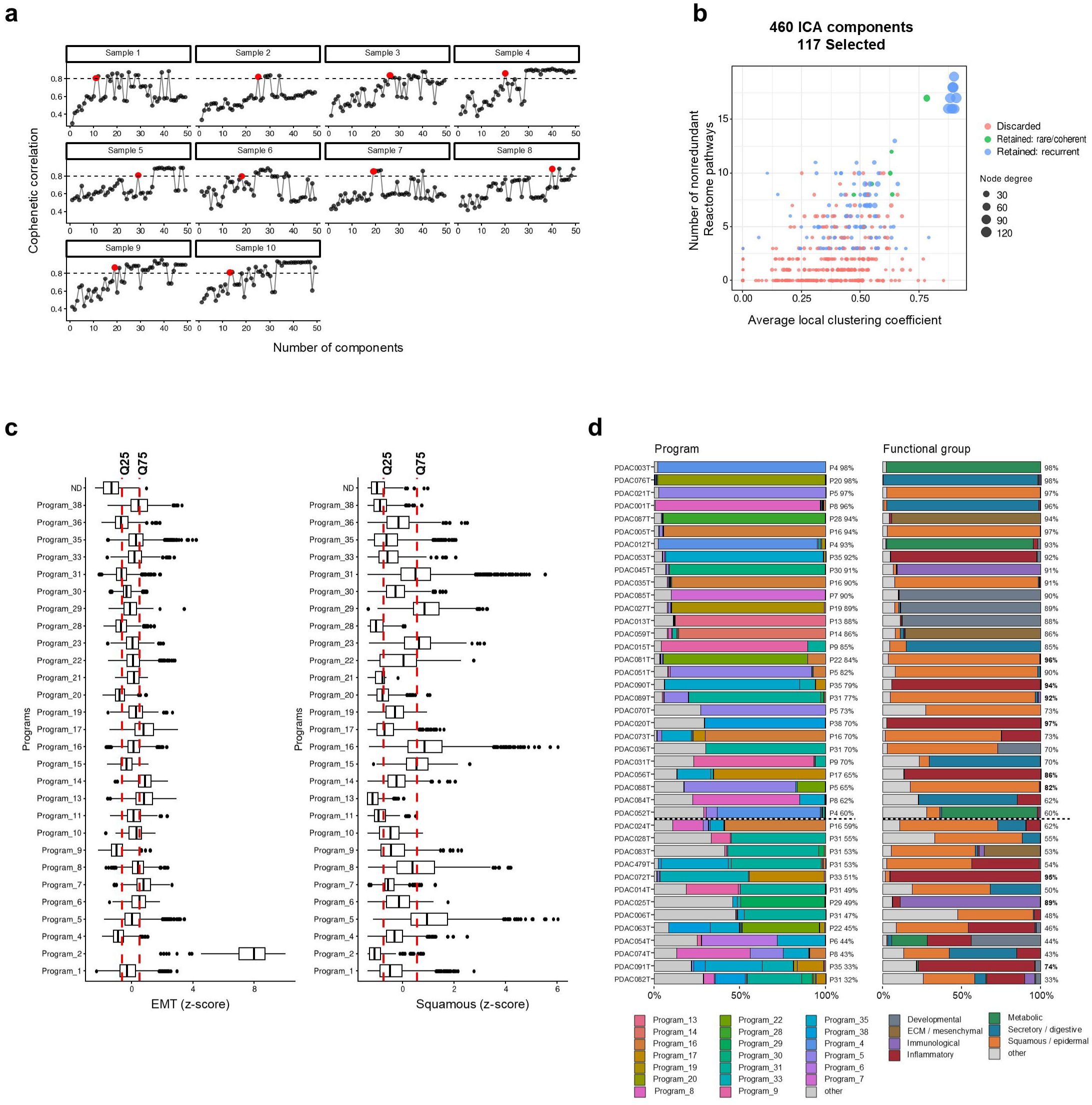
Identification, selection and distribution of recurrent transcriptional programs. **a**, Selection of independent component analysis (ICA) dimensionality across ten balanced subsamples. Cophenetic correlations between component-derived and original cell dendrograms are plotted against the number of components evaluated (2-50). Red points indicate the first solutions exceeding the predefined threshold of 0.8 (dashed line). **b**, Filtering of 460 candidate ICA components according to STRING network coherence and Reactome pathway enrichment. Components are positioned by their average local STRING clustering coefficient and number of non-redundant enriched Reactome pathways. Point size represents network node degree; colours distinguish discarded, recurrent and rare but coherent components. A total of 117 components were retained. **c**, Distribution of EMT (left) and squamous (right) signature z-scores among cells assigned to each of the 28 retained transcriptional programs and unassigned cells (ND). Boxes indicate medians and interquartile ranges, whiskers extend to 1.5 times the interquartile range, and individual points indicate outliers. Dashed red lines mark the 25th and 75th percentiles of the overall score distributions. **d**, Composition of individual PDCs according to transcriptional programs (left) and functional categories (right). Stacked bars indicate the proportion of cells assigned to each category; the dominant program and functional category are annotated with their respective percentages. Cultures are ordered by the representation of their predominant program.

**Supplementary Figure 2.**
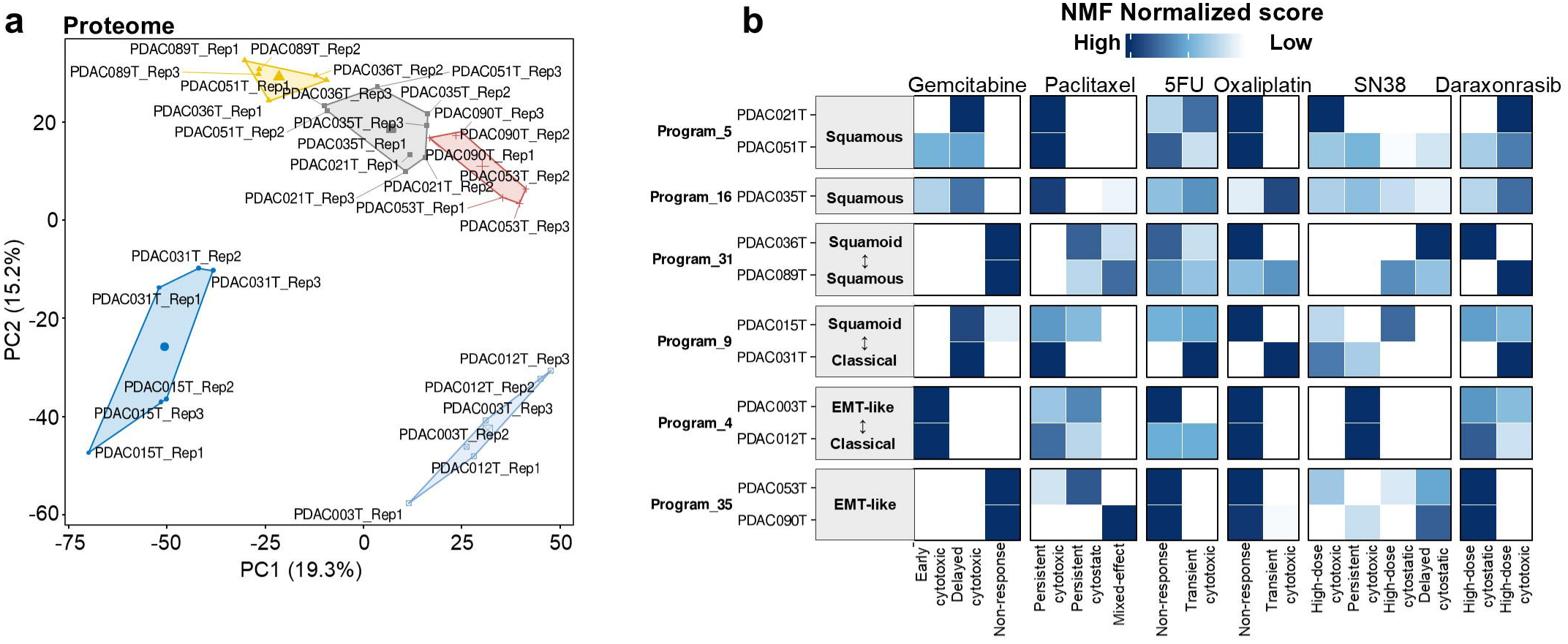
Proteomic heterogeneity and pharmacological response patterns across patient-derived PDAC cultures. **a**, Principal-component analysis (PCA) of proteomic profiles from 11 patient-derived PDAC cultures, with three replicate measurements per culture (PC1, 19.3% of variance; PC2, 15.2%). Points represent individual replicate profiles, labelled by culture and replicate number. Polygons indicate the convex hulls of cultures grouped by dominant transcriptional program, illustrating similarities and differences in their proteomic configurations. **b**, Normalised coefficients from non-negative matrix factorisation (NMF) of concentration- and time-dependent pharmacological responses to six agents. NMF was performed independently for each drug, retaining two response patterns for 5-fluorouracil, oxaliplatin and daraxonrasib, three for gemcitabine and paclitaxel, and four for SN38. Columns represent response patterns annotated according to timing, concentration dependence and GR-response category; rows represent individual cultures grouped by dominant transcriptional program and state assignment, as in Fig. 5a. Coefficients were normalised within each culture, and colour intensity indicates the relative contribution of each pharmacological response pattern rather than absolute drug sensitivity

**Supplementary Figure 3.**
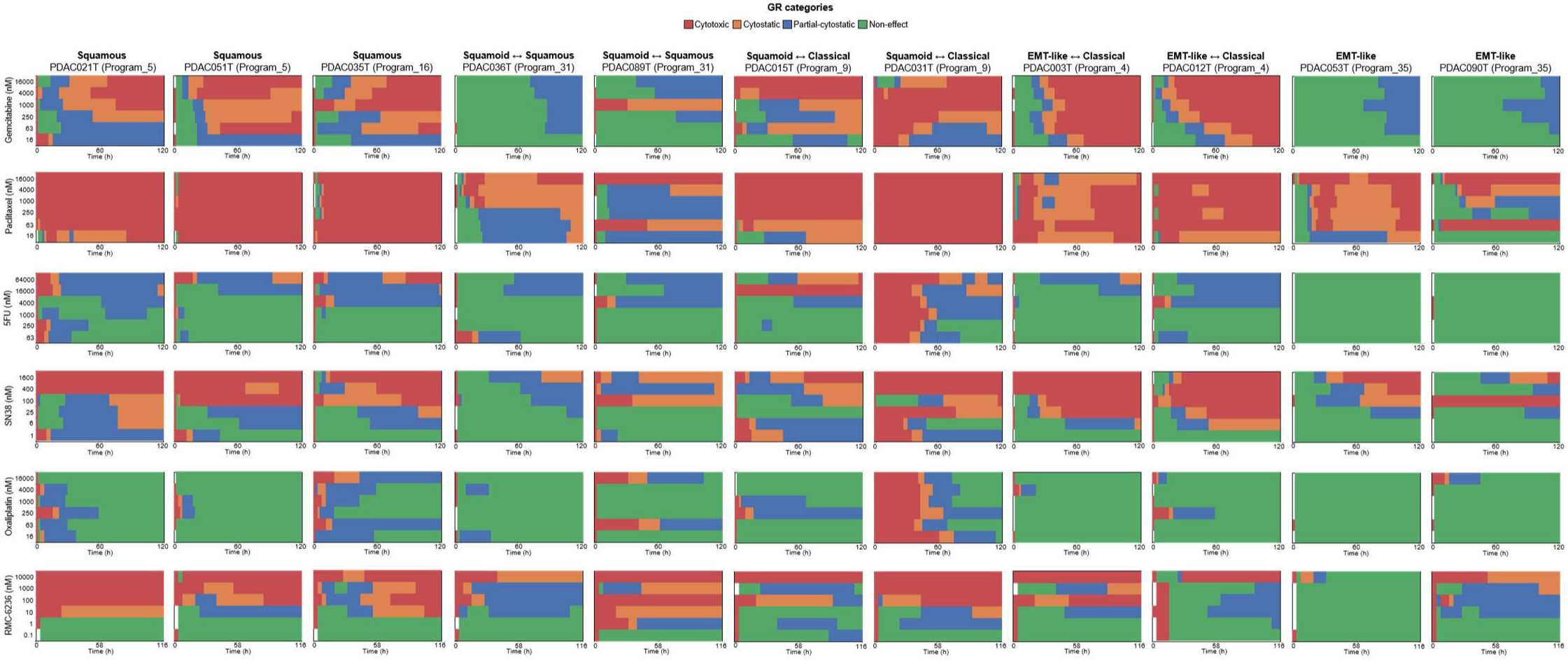
**Time- and concentration-dependent pharmacological responses across patient-derived PDAC cultures**. Growth-rate-corrected (GR) response profiles of 11 patient-derived PDAC cultures exposed to gemcitabine, paclitaxel, 5-fluorouracil (5FU), SN38, oxaliplatin or daraxonrasib. Columns represent individual cultures grouped by dominant transcriptional program (Programs 5, 16, 31, 9, 4 and 35) and annotated with their predominant tumour-cell state or mixed-state composition. Rows represent therapeutic agents. Each heatmap displays GR-response categories across six drug concentrations (vertical axis) and successive treatment times (horizontal axis, hours): cytotoxic (GR < 0, red), cytostatic (0 ≤ GR ≤ 0.25, orange), partially cytostatic (0.25 < GR ≤ 0.75, blue) and no effect (GR > 0.75, green). Categories were derived from confluence-based growth measurements normalised to untreated controls. These profiles illustrate differences in response onset, persistence and concentration dependence across transcriptional configurations and provide the time-resolved measurements summarised in Fig. 5.

**Supplementary Figure 4.**
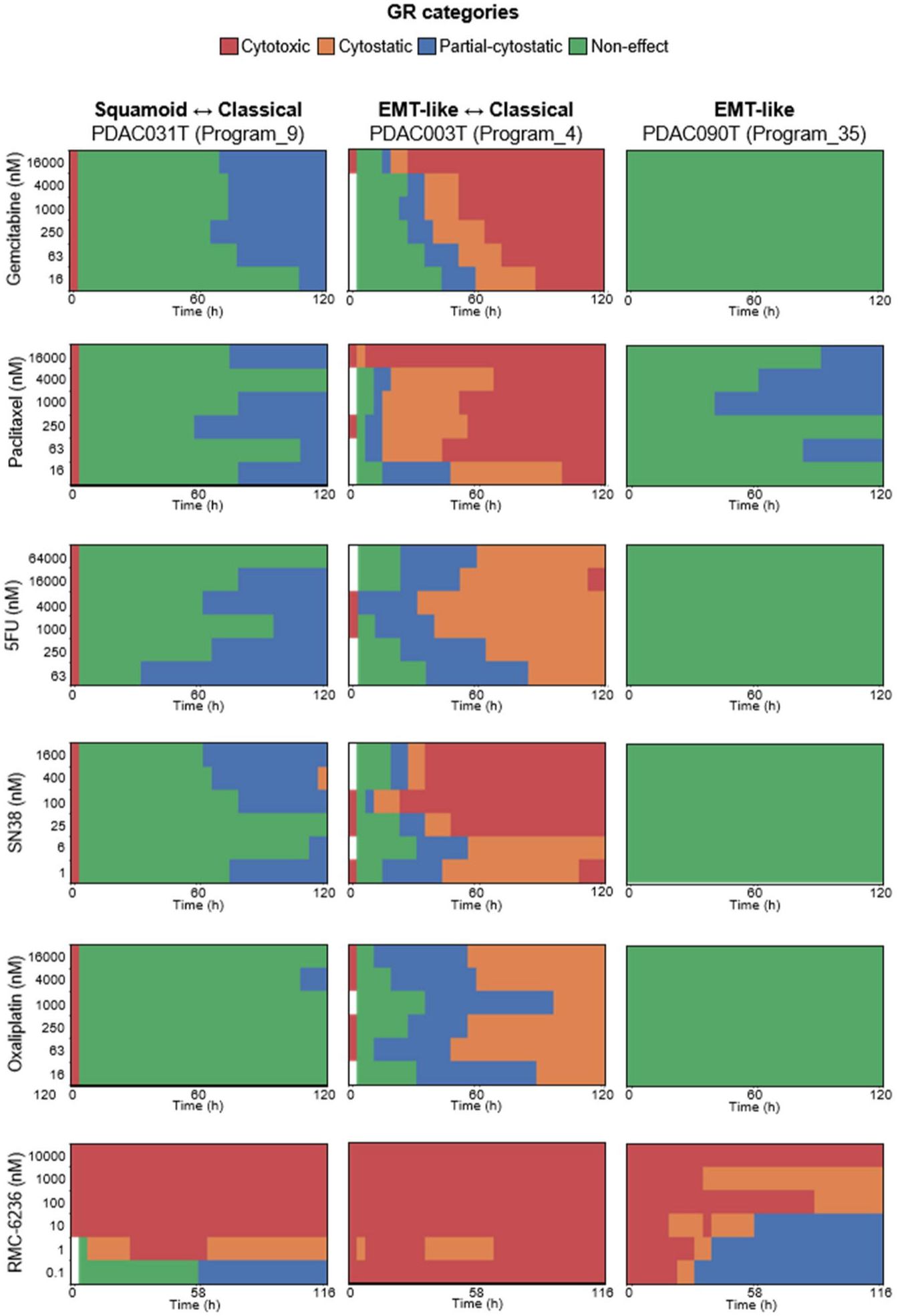
Time- and concentration-dependent pharmacological responses following treatment with ATF3 inducer 1. Growth-rate-corrected (GR) response profiles of three patient-derived PDAC cultures representing distinct transcriptional configurations PDAC031T (Program 9), PDAC003T (Program 4) and PDAC090T (Program 35,) following combined exposure to ATF3 inducer 1 and gemcitabine, paclitaxel, 5-fluorouracil (5FU), SN38, oxaliplatin or daraxonrasib (RMC-6236). Columns represent individual cultures and rows the six therapeutic agents. Heatmaps display GR-response categories across drug concentrations (vertical axis, nM) and treatment duration (horizontal axis, hours): cytotoxic (GR < 0, red), cytostatic (0 ≤ GR ≤ 0.25, orange), partially cytostatic (0.25 < GR ≤ 0.75, blue) and no effect (GR > 0.75, green). Categories were derived from confluence-based growth measurements relative to untreated controls. These profiles illustrate the temporal and concentration-dependent responses underlying the changes in GR-category frequencies presented in Fig. 6d.

## References

1. Sung, H. et al. Global Cancer Statistics 2020: GLOBOCAN Estimates of Incidence and Mortality Worldwide for 36 Cancers in 185 Countries. CA Cancer J. Clin. 71, 209–249 (2021).

2. Neoptolemos, J. P. et al. Therapeutic developments in pancreatic cancer: Current and future perspectives. Nat. Rev. Gastroenterol. Hepatol. 15, 333–348 (2018).

3. Golan, T. et al. Maintenance Olaparib for Germline BRCA -Mutated Metastatic Pancreatic Cancer . New England Journal of Medicine 381, 317–327 (2019).

4. O’Reilly, E. M. et al. Randomized, multicenter, phase II trial of gemcitabine and cisplatin with or without veliparib in patients with pancreas adenocarcinoma and a germline BRCA/PALB2 mutation. Journal of Clinical Oncology 38, 1378–1388 (2020).

5. Schram, A. M. et al. Efficacy of Zenocutuzumab in NRG1 Fusion–Positive Cancer . New England Journal of Medicine 392, 566–576 (2025).

6. O’Reilly, E. M. et al. Daraxonrasib or Chemotherapy in Previously Treated Metastatic Pancreatic Cancer. New England Journal of Medicine 395, 325–337 (2026).

7. França, G. S. & Yanai, I. A mechanism for adaptive genome regulation in cancer. Nature 2026 652:8110 652, 581–590 (2026).

8. Huang, S., Ernberg, I. & Kauffman, S. Cancer attractors: A systems view of tumors from a gene network dynamics and developmental perspective. Semin. Cell Dev. Biol. 20, 869–876 (2009).

9. Gupta, P. B. et al. Stochastic state transitions give rise to phenotypic equilibrium in populations of cancer cells. Cell 146, 633–644 (2011).

10. Hangauer, M. J. et al. Drug-tolerant persister cancer cells are vulnerable to GPX4 inhibition. Nature 2017 551:7679 551, 247–250 (2017).

11. Shaffer, S. M. et al. Rare cell variability and drug-induced reprogramming as a mode of cancer drug resistance. Nature 2017 546:7658 546, 431–435 (2017).

12. França, G. S. et al. Cellular adaptation to cancer therapy along a resistance continuum. Nature 631, 876–883 (2024).

13. Juiz, N. et al. Basal-like and classical cells coexist in pancreatic cancer revealed by single-cell analysis on biopsy-derived pancreatic cancer organoids from the classical subtype. FASEB Journal 10.1096/fj.202000363RR (2020) doi:10.1096/fj.202000363RR.

14. Chan-Seng-Yue, M. et al. Transcription phenotypes of pancreatic cancer are driven by genomic events during tumor evolution. Nat. Genet. 52, 231–240 (2020).

15. Hayashi, A. et al. A unifying paradigm for transcriptional heterogeneity and squamous features in pancreatic ductal adenocarcinoma. Nature Cancer 2020 1:1 1, 59–74 (2020).

16. Nicolle, R. et al. Establishment of a pancreatic adenocarcinoma molecular gradient (PAMG) that predicts the clinical outcome of pancreatic cancer. EBioMedicine 57, (2020).

17. Hwang, W. L. et al. Single-nucleus and spatial transcriptome profiling of pancreatic cancer identifies multicellular dynamics associated with neoadjuvant treatment. Nature Genetics 2022 54:8 54, 1178–1191 (2022).

18. Werba, G. et al. Single-cell RNA sequencing reveals the effects of chemotherapy on human pancreatic adenocarcinoma and its tumor microenvironment. Nature Communications 2023 14:1 14, 1–16 (2023).

19. Zhang, Y. et al. Single-Cell Analysis of Chemotherapy-induced Remodeling Reveals CD276-driven Basal-like Chemoresistance in Pancreatic Cancer. Gastroenterology 170, 769–786 (2026).

20. Shiau, C. et al. Spatially resolved analysis of pancreatic cancer identifies therapy-associated remodeling of the tumor microenvironment. Nature Genetics 2024 56:11 56, 2466–2478 (2024).

21. Raghavan, S. et al. Microenvironment drives cell state, plasticity, and drug response in pancreatic cancer. Cell 184, 6119–6137.e26 (2021).

22. Grünwald, B. T. et al. Spatially confined sub-tumor microenvironments in pancreatic cancer. Cell 184, 5577–5592.e18 (2021).

23. Di Chiaro, P. et al. Mapping functional to morphological variation reveals the basis of regional extracellular matrix subversion and nerve invasion in pancreatic cancer. Cancer Cell 42, 662–681.e10 (2024).

24. Müller-Dott, S. et al. Expanding the coverage of regulons from high-confidence prior knowledge for accurate estimation of transcription factor activities. Nucleic Acids Res. 51, 10934–10949 (2023).

25. Conroy, T. et al. Five-Year Outcomes of FOLFIRINOX vs Gemcitabine as Adjuvant Therapy for Pancreatic Cancer: A Randomized Clinical Trial. JAMA Oncol. 8, 1571–1578 (2022).

26. Nicolle, R., et al. Prediction of Adjuvant Gemcitabine Sensitivity in Resectable Pancreatic Adenocarcinoma Using the GemPred RNA Signature : An Ancillary Study of the PRODIGE-24 / CCTG PA6 Clinical Trial. 42,.

27. Fraunhoffer, N. et al. A Transcriptomic-Based Tool to Predict Gemcitabine Sensitivity in Advanced Pancreatic Adenocarcinoma. Gastroenterology 476–480 (2022) doi:10.1053/j.gastro.2022.11.035.

28. Fraunhoffer, N. A. et al. Multi-omics data integration and modeling unravels new mechanisms for pancreatic cancer and improves prognostic prediction. NPJ Precis. Oncol. 6, (2022).

29. Laise, P. et al. Developmental and MAPK-responsive transcription factors regulate distinct malignant cell states and associated genetic dependencies in pancreatic cancer. Nature Genetics 2026 58:9 58, 2226–2239 (2026).

30. Kalfakakou, D. et al. Clonal heterogeneity in human pancreatic ductal adenocarcinoma and its impact on tumor progression. Nature Genetics 2026 58:11 58, 2910–2923 (2026).

31. Aronchik, I. et al. Acquired resistance to the RAS(ON) multi-selective inhibitor daraxonrasib guides rational combination therapy strategies in pancreatic cancer. Nat. Med. 32, (2026).

32. Abuelafia, A. M. et al. KRAS inhibition reverses chemotherapy resistance promoted by therapy-induced senescence-like in pancreatic ductal adenocarcinoma. Transl. Oncol. 57, (2025).

33. Böpple, K. et al. ATF3 characterizes aggressive drug-tolerant persister cells in HGSOC. Cell Death Dis. 15, (2024).

34. Azizi, N. et al. Loss of activating transcription factor 3 prevents KRAS-mediated pancreatic cancer. Oncogene 2021 40:17 40, 3118–3135 (2021).

35. Chocoloff, V. et al. Single-cell transcriptomic profiling of patient-derived pancreatic ductal adenocarcinoma primary cell cultures. Scientific Data 2026 13:1 13, 1145-(2026).

